# Polyploidy drives DNA methylation patterns and gene expression variability differences in the stony coral *Pocillopora acuta*

**DOI:** 10.64898/2026.12.07.772048

**Authors:** E.L. Strand, T.G. Stephens, E. Chille, K.H. Wong, D. Bhattacharya, H.M. Putnam

## Abstract

Climate change is creating challenges for coral survival, making it critical to understand the mechanisms of organismal resilience in changing environments. Epigenomic changes may regulate gene expression to alleviate cellular stress, but this capacity is based on genome content and structure. In this study, we evaluated the effects of both environmental stress treatment and polyploidy on DNA methylation patterns in the Hawaiian reef building coral, *Pocillopora acuta*. Polyploidy primarily explained global DNA methylation levels and gene body DNA methylation patterns, with diploid corals exhibiting the highest levels, in comparison to two clades of triploid *P. acuta* (triploid 1 and triploid 2). In diploids, higher methylation was associated with DNA maintenance and cell cycle integrity, metabolic processes, and chromatin and transcriptional regulation. Triploids showed higher methylation of functions related to structural organization, buffering cellular imbalance, and maintaining homeostasis. Differential expression analyses revealed that epigenetic machinery related genes, including most types of histone modifications, were more highly expressed in triploids. Overall, polyploidy drove differences in DNA methylation patterns, gene expression variability, and expression of genes involved in epigenetic mechanisms. Despite these molecular pattern differences, *P. acuta* fragments showed substantial bleaching and mortality in extended heatwave and ocean acidification conditions, suggesting this species will be sensitive to future climate change. Future work focused on uncoupling genetic influences on epigenetic regulation will be critical for eco-evolutionary understanding of reef resilience under climate change.

## Introduction

Stony corals are the foundation of coral reef ecosystems that afford vast economic value (Brander et al., 2007), support biodiversity (Brandl et al., 2019), provide food resources that sustain local populations (Mellin et al., 2022), as well as coastal protection (Harris et al., 2018). However, climate change induced conditions such as ocean warming and acidification are applying increasing pressure on coral survival around the world (Krämer et al., 2022; Smith et al., 2016). Corals are holobionts (i.e., a coral host with multiple algal, fungal, and prokaryotic associates) that form a symbiosis with single celled dinoflagellates in the family Symbiodiniaceae. This symbiosis fuels holobiont growth and reef calcification (Roth 2014) by translocation of carbon products supporting the majority of host metabolism (Muscatine et al., 1984). However, the Symbiodiniaceae can also be the Achilles heel of the holobiont, because photosynthesis and the photosynthetic apparatus are temperature sensitive (Brown 1997), often resulting in holobiont dysbiosis, loss of the endosymbionts through bleaching, and reactive oxygen and nitrogen damage to remaining host and symbiotic cells (Lesser 1997; Helgoe et al., 2024; Bhattacharya et al., 2026).

Given that increasing temperatures have now driven several mass bleaching and mortality events in the last ten years (Reimer et al., 2024), understanding the mechanisms underlying the stress tolerance of a coral holobiont is imperative. To date, thermal tolerance in corals has been linked to their algal (Buerger et al., 2020; Howells et al., 2012) and microbial symbiotic communities (Abrego et al., 2008; Bourne et al., 2016), host coral genetics (Drury 2020; Dilworth et al., 2021; Nandi et al., 2026), the holobiont physiological state at the time of stress (Qin et al., 2020; Strand et al., 2024), and the effects of environmental history (Brown et al., 2000; Ainsworth et al., 2016). More recently, epigenetic gene expression regulation or heritable, post-synthesis markings on DNA that do not alter the genome itself (Suzuki and Bird 2008) have been linked to coral phenotypic plasticity (Putnam et al., 2016; Torda et al., 2017; Eirin-Lopez and Putnam 2019, Putnam 2021).

Epigenetic mechanisms of gene expression regulation include: 1) DNA methylation: the addition of a methyl group to a cytosine nucleotide, 2) Histone modifications: chromatin organization via histone variants and posttranslational modifications, and 3) Noncoding RNAs, including micro-RNAs, long non-coding RNAs, and short interfering RNAs. In invertebrates, DNA methylation, located primarily in gene bodies, is the most well-studied epigenetic mechanism to date (Sarda et al., 2012; Roberts and Gavery 2012; Eirin-Lopez and Putnam 2019; Johnson and Wong 2026). Genes with higher gene body methylation tend to be “housekeeping” genes whereas genes with lower methylation are associated with stress response (Dixon et al., 2014; Dimond and Roberts 2016; Sarda et al., 2012; Gavery and Roberts 2010). The regulatory mechanism of DNA methylation for gene expression remains unclear; highly methylated genes tend to have higher transcript abundances and lower transcription variability compared to lowly methylated genes (Dixon et al., 2016; Gavery and Roberts 2013; Liew et al., 2018), yet the correlation of gene expression levels and DNA methylation levels is low or absent in some genes (Dixon and Matz 2022; Abbott et al., 2024).

Although methylation patterns may be environmentally responsive, epigenetics is inherently intertwined with genetics (Adrian-Kalchhauser et al., 2020). Genetic structure appears to determine DNA methylation patterns more than environmental exposures, as seen in eastern oysters (Johnson et al., 2022), Olympian oysters (Silliman et al., 2023), and Caribbean branching *Porites* spp. (Dimond et al., 2017). Specifically in corals, genotype can explain ∼2-3x the variance in DNA methylation compared to the location of the sample on a branch (i.e., microenvironment) or bleaching condition (Durante et al., 2019). Due to the nature of invertebrate DNA methylation being primarily located on CpG dinucleotides, the density of CpGs within the genome will impact methylation potential. Additionally, genetic variants, referred to as methylation quantitative loci (mQTLs), can influence methylation levels at other CpG dinucleotides, as observed in invertebrates (Silliman et al., 2023).

Therefore, genetics influences DNA methylation patterns, present both within and across species. For example, Trigg et al. (2022), found substantial differences in global DNA methylation levels in two species of coral (∼3% vs. 11%) and recent studies found these results across genotypes within species (Hackerott et al., 2023; Mansoor et al., 2026). It follows that the larger within-species differences in genetics, for example in ploidy, the greater divergence is expected in DNA methylation. Ploidy is a critical factor that can contribute to phenotype (Lopez et al., 2019). Polyploidy results from genome duplication that lead to a greater amount of genetic material in either somatic or germline cells (Van de Peer et al., 2017). Historically, polyploidization was considered an “evolutionary dead-end”, but it could have potentially short-term adaptive effects on populations from increased genomic diversity and its functional implications (Van de Peer et al., 2017; Anneberg et al., 2023). Where polyploidy and DNA methylation have been examined in plants and oysters, there are large and substantial effects of ploidy on both the amount and patterns of DNA methylation in the genome to regulate duplicated genes (Zhou and Gui 2023; Sun et al., 2022; Shan et al., 2024). Altered epigenetic patterns in polyploids can also include large methylation level changes related to transposable element activation (Shan et al., 2024; Zhang et al., 2015). As a result, DNA methylation may be a mechanism for polyploids to balance gene-dosage effects (Zhang et al., 2015). Although rarer in animals than in plants, polyploidy has been documented in corals, specifically *Acropora* spp. (Mao 2020; Kenyon 1994) and *Pocillopora acuta* (Stephens et al., 2023), as well as other marine invertebrates (Sun et al., 2022; Goldman et al., 1983; Weiss et al., 2018; Tweeten and Morris 2016). Therefore, the study of the effects of ploidy on DNA methylation in corals is warranted and timely.

Here we leverage an extensive experimental time series that simulated an extended heatwave and ocean acidification scenario for two months followed by a two month recovery period that examined the physiological (Strand et al., 2024) and transcriptomic response (Chille et al., 2024), as well as polyploidy genetic structure (Stephens et al., 2023) of the thermally-sensitive Hawaiian reef-building coral, *Pocillopora acuta*, to investigate genetic-epigenetic interactions in corals. Stephens et al., (2023) found that two-thirds of *P. acuta* individuals from the study were triploid, which represents the first-time polyploidy has been found in Kāneʻohe Bay, Oʻahu, Hawaiʻi and in the genus *Pocillopora*. Strand et al., (2024) found that *P. acuta* exhibited a more pronounced physiological response, higher bleaching intensity, and lower survival rates than its more heat tolerant counterpart in Kāneʻohe Bay, *Montipora capitata*. Despite large physiological responses to high temperature, Chille et al., (2024) found that gene expression patterns were largely dominated by polyploidy rather than the heatwave and ocean acidification stressors. With this information, we analyzed DNA methylation patterns in *P. acuta* diploids and triploids to test the hypothesis that methylation patterns are linked to polyploidy, as reported in other organisms (e.g., plants and oysters). This study is the first to our knowledge to characterize the DNA methylation patterns and describe functional differences in DNA methylation between ploidy groups in corals. In addition, we assessed the differences among ploidy groups in DNA methylation patterns on global gene expression variability, expression of epigenetic machinery proteins, and specificity to symbiont communities.

## Methods

### Experimental design and sample collection

Samples were selected from an experiment conducted at the Hawaiʻi Institute of Marine Biology in Kāneʻohe Bay, Oʻahu, Hawaiʻi, described in Strand et al., (2024). In brief, fragments (one fragment per colony) of *Pocillopora acuta* were collected from six reef sites in Kāneʻohe Bay (Figure 1A-B) and exposed to an environmentally and seasonally realistic extended heat wave scenario (+2 °C above ambient) from September - January 2018. Coral fragments were randomly allocated to one of four treatments for a two-month stress and subsequent two-month recovery period: Ambient Temperature Ambient pCO_2_ (ATAC; 28-26°C, pH 8.03), Ambient Temperature High pCO_2_ (ATHC; 28-26°C, pH 7.67), High Temperature Ambient pCO_2_ (HTAC; 29.47°C, pH 8.01), and High Temperature High pCO_2_ (HTHC; 29.59°C, pH 7.64) (Figure 1C; see details in Strand et al., 2024). Throughout the four-month time period, coral fragments were sampled for physiological and molecular analyses. For molecular sampling, whole fragments were snap-frozen in liquid nitrogen and stored at -80 °C. The complete dataset for survivorship probability, color score, growth rates, multivariate physiological state, and Symbiodiniaceae communities are reported in Strand et al., (2024) and gene expression and ploidy analyses are reported in Stephens et al., (2023) and Chille et al., (2024). Here we analyze the subset of samples comprising this dataset of five time points (30-hour, 2-week, 4-week, 8-week, 12-week) for color score, Symbiodiniaceae composition using the ITS2 marker, gene expression along with a fully novel dataset of coral host DNA methylation.

**Figure 1.**
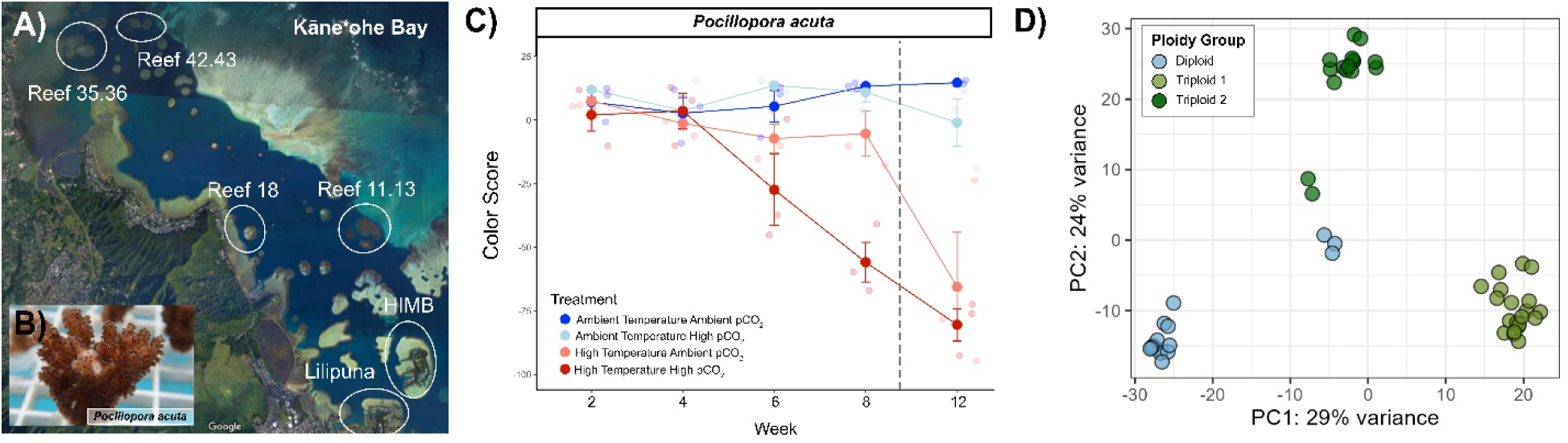
Experimental design for *P. acuta* molecular analyses. A) Field collection sites in Kāneʻohe Bay, Oʻahu, Hawaiʻi. Six sites were sampled including Lilipuna dock, HIMB, Reef 18, Reef 11.13, Reef 35.36, and Reef 42.43. B) Image of study species, *Pocillopora acuta*. C) Color score results of the molecular samples over the course of the exposure period (week 2-8) and in recovery (week 12). The dotted line indicates when stress treatments were turned off (Strand et al., 2024). D) Differential gene expression results that support polyploidy driven expression patterns.

### Color Score

Photographs of each coral fragment were taken weekly with a red, blue, and green (RGB) color standard ruler and analyzed in ImageJ (Schneider et al., 2012) to extract mean RGB color value for each standard and coral fragment. Extracted coral values were normalized to RGB standard values and the final color score was quantified as Principal Component 1 (PC1) from a principal components analysis (PCA) following the analytical approach of (Edmunds et al., 2003). Color score data were initially generated in Strand et al., (2024) and reduced to only the molecular fragments within this study for novel statistical analysis and visualization. Color scores values were transformed (log_10_(value +100)) and a Type III ANOVA was performed to assess the significance of a linear model with Time * Temperature * pCO_2_ as interacting factors.

### DNA and RNA Extractions

Dual DNA/RNA extractions were done as described in Strand et al., (2024). In brief, a small clipping of the snap-frozen coral fragment was placed in a 2 mL microcentrifuge tube with 0.5 mm glass beads (Fisher Scientific Catalog. No 15-340-152) with 100 μL of DNA/RNA shield to be homogenized for 1 minute for *P. acuta*. The supernatant was used in the Zymo Quick-DNA/RNA Miniprep Plus Kit (Catalog #D7003T) according to manufacturer’s instructions with modifications described in Strand et al., (2024). DNA and RNA quantity (ng μL^-1^) was measured with Broad-range DNA and High Sensitivity RNA ThermoFisher Qubit Fluorometer kit. Quality was assessed for DNA using a 1% agarose gel and gel electrophoresis and for RNA using a broad range RNA screentape and Agilent TapeStation 4200 system. RNAseq was generated with strand-specific poly-A selected mRNA library preparation and paired-end 2x150 bp sequencing on an Illumina NovaSeq 6000 platform at GENEWIZ (Azenta) according to Stephens et al., (2023). Extracted DNA was used for whole genome bisulfite sequencing (WGBS) as described below.

### Internal Transcribed Spacer 2 (ITS2) Sequencing

Symbiont community identification via ITS2 amplicon sequencing is described in Strand et al. (2024). Briefly, the ITS2 region was amplified from extracted DNA using ITS2 forward and reverse primers (LaJeunesse and Trench 2000): Forward 5′ [GAATTG CAG AAC TCC GTG TCG TCG GCA GCGTCA GATGTG TATAAG AGACAG] 3′ and Reverse [GGGATC CATATGCTTAAG TTCAGCGGGTGTCTCGTG GGC TCG GAG ATG TGT ATA AGA GAC AG]. Each sample was run in triplicate and pooled prior to a second indexing PCR and 2x250 bp paired-end sequencing on an Illumina MiSeq at the RI-INBRE Molecular Informatics Core (MIC) at the University of Rhode Island (RI, USA). Raw sequences were analyzed using SymPortal (symportal.org; Hume et al., 2019; v0.3.21-foss-2020b) to assign ‘ITS2 Type Profiles’. Data from only the molecular fragments within this study were analyzed and visualized.

### Pocillopora acuta population structure and polyploidy analysis

Polyploidy categorization methods for these samples are described in (Stephens et al., 2023). In brief, single-nucleotide polymorphisms (SNPs) variants and insertion and deletion (INDELs) variants were identified from cleaned RNA-Seq samples using the GATK workflow (v4.2.0.0; Van der Auwera and O’Connor 2020). Haplotypes were called using the gatk HaplotypeCaller function and genotyped with the gatk GenotypeGVCFs function. The resulting BAM files from the gatk SplitNCigarReads function were used to assess polyploidy with nQuire (Weiß et al., 2018). To confirm ploidy status for each sample, the distribution of the portion of reads that support each allele at biallelic sites was visualized. A peak at 0.5 represents a diploid sample and two peaks at 0.3 and 0.6 represent a triploid sample. Five clades of *P. acuta* are reported in (Stephens et al., 2023). Here we combined the closely related groups 1 and 2 as “Triploid 1” (T1), groups 3 and 4 were combined to create ploidy group “Triploid 2” (T2) because each of those groups are a different lineage (Stephens et al., 2023), and groups 5 and 6 were combined to create ploidy group “Diploid’’ (D). Coral samples that were considered outliers (‘outliers’ and ‘Group 7’) from the clade groups from (Stephens et al., 2023) were removed from subsequent analyses. Two samples were also removed due to low reads likely due to sequencing error. This resulted in more robust and balanced sample sizes of n=15 Diploid corals, n=20 Triploid 1 corals, and n=16 Triploid 2 corals for statistical analyses.

### RNA-Seq bioinformatic processing

Pre-processing, alignment to the reference genome, and gene counts matrix generation steps for these samples are outlined in Chille et al. (2024). In brief, RNA-seq reads were trimmed to remove adapters and low-quality regions using Cutadapt (v2.9; Martin 2011) with the following parameters: –nextseq-trim 10 –minimum-length 25 -a AGATCGGAAGAGCACACGTCTGAACTCCAGTCAC -A AGATCGGAAGAGCGTCGTGTAGGGAAAGAGTGTA. Resulting reads were further filtered to remove poly-G regions from the 5’-ends of read 2 (R2 files) of each pair using Cutadapt with the following parameters: -G G(20) -e 0.0 -n 10 --minimum-length 25. Read quality was assessed with FastQC (v0.11.7) and MultiQC (v1.9) using default parameters (Ewels et al., 2016). Gene expression counts of predicted protein-coding genes were generated using Salmon (v1.6.0; Patro et al., 2017) and the *P. acuta* reference genome version 2 (Stephens et al., 2022) with the following parameters: --validateMappings --seqBias --gcBias --libType ISR and the reference genome used as a decoy during index building. The generated counts matrix was used in the following gene expression analyses.

### Gene expression of epigenetic machinery analysis

Expression levels of genes involved in epigenetic modification pathways were analyzed to characterize epigenetic mechanisms (e.g., histone modifications, epitranscriptome) that may be acting to regulate polyploidy in addition to DNA methylation. Protein sequences from (Fellous and Shama 2019) were searched using tBLASTn against the *P. acuta* genome cds (*e*-value 1e^-5^, filtered for a single best hit per query based on *e*-value and bitscore), resulting in 327 genes identified. The associated Ensembl protein IDs were searched in Ensembl Biomart using the R package biomaRt (v2.68.0; Durinck et al., 2009) for gene and GO annotation information. Resulting annotated genes from Fellous and Shama (2019), along with annotated genes from the *P. acuta* genome (Stephens et al., 2023) were labeled as strong evidence for epigenetic function if annotations contained the following terms: “DNA methyl”, “histone”, “methyltransferase”, “demethylase”, “acetyltransferase”, “deacetylase”, “polycomb”, and “trithorax”. This resulted in 357 unique genes strongly associated with epigenetic function terms. Of these, 313 had gene expression data available in this study (Supplemental Table S1) and were used for analysis. Type III ANOVA with p-values adjusted using Benjamini-Hochberg (BH) false discovery rate (FDR). Genes with FDR-adjust p-values <0.05 were retained for Tukey HSD post-hoc comparisons, followed by an additional BH correction across post-host p-values. Within the significantly differentially expressed genes, gene annotations were manually curated further by functions not related to epigenetic machinery (e.g., “Histone RNA hairpin-binding protein”). The difference in mean variance stabilized transformed (VST) expression levels (Triploid 1 - Diploid and Triploid 2 - Diploid) were visualized for ploidy contrasts.

### Whole Genome Bisulfite Sequencing (WGBS) Library Preparation

*Pocillopora acuta* samples from the five time points (30-hour, 2-week, 4-week, 8-week, 12-week) were prepared for WGBS analysis. A total of 10 ng of extracted DNA was used as input for the Pico Methyl-seq Library Prep Kit (Zymo Research) according to manufacturer’s instructions with the following modifications: 8 PCR cycles in the first amplification, 10 PCR cycles in the second amplification, KAPA HiFi HotStart Ready Mix replaced Library Amp Master Mix (2X) in the second amplification. 1 μL of combined i5 and i7 indices and 13 μL of KAPA HiFi HotStart Ready Mix was used in the second amplification. The resulting DNA quantity (ng μL^-1^) was measured using Broad Range dsDNA Qubit standards and a ThermoFisher Qubit Fluorometer. Quality and library size were assessed using a Genomic D5000 Screentape on an Agilent TapeStation 4200 system. The libraries were pooled in equimolar amounts and sequenced on a single Illumina NovaSeq S4 flow cell lane for 2 x 150 bp sequencing at DNA Link (Seoul, Korea).

### Whole Genome Bisulfite Sequencing (WGBS) bioinformatic processing

The computational resources for this work were provided by the University of Rhode Island’s partnership with the Unity Research Computing Platform, a multi-institutional cluster led by the University of Massachusetts and the University of Rhode Island. Raw FastQ sequences files from DNALink were uploaded to and analyzed on the high performance computing cluster, Unity. Quality of the raw 150 bp reads were analyzed using FastQC (v0.11.9-Java-11) and MultiQC (v1.9-intel-2020a-Python-3.8.2; Ewels et al., 2016; Supplemental Figure S1). The NF-core methylseq pipeline using Nextflow (v21.03.0; Ewels et al., 2020) was used to process raw data, align reads, and perform quality control using the Bismark aligner (Krueger and Andrews 2011) and the *P. acuta* reference genome version 2 (Stephens et al., 2022). Based on the MultiQC report, different 3’ and 5’-end clipping parameters were tested to optimize processed read quality and reduce m-bias on both R1 and R2 reads. Final clipping parameters (--clip_r1/2 and --three_prime_clipr1/2 flags) were all set to 10. Two samples (#2197 and #1225) were removed from analyses due to high methylation bias and sequencing error. Post-filtering, each sample contained an average of 60 million reads (Fastqc and bismark quality results reported in Fig. S1-2). Resulting deduplicated strands were merged and CpG dinucleotide methylation calls were calculated with coverage2cytosine function in Bismark. In addition to calling CpG dinucleotide methylation, BISulfite-seq CUI Toolkit (BISCUIT) (Zhou et al., 2024) was used to extract single nucleotide polymorphisms (SNPs) from the deduplicated bam files using the biscuit pileup and biscuit vcf2bed commands. Following SNP calling, SNPs were filtered with bcftools (Li 2011) with -i ’FILTER=“PASS” && QUAL>=20 && FORMAT/DP>=3 && FORMAT/DP<=20’. SNPs from all samples were merged into a single file and filtered to SNPs at CT positions and removed from the CpG dinucleotide methylation calls. BEDTools (2.27.1-foss-2018b; Quinlan and Hall 2010) functions ‘sort’, ‘intersectBed’, and ‘multiIntersectBed’ were used to filter out CpG loci with <5X coverage, those not found in all samples, and those that did not map to gene bodies within the *P. acuta* annotated genome (version 2 GFF file; Stephens et al., 2022).

### Differentially methylated gene analysis

The resulting bed files were analyzed using R software (version 4.2.0) in RStudio (version 2022.07.2). Genes containing >5 CpGs (Liew et al., 2018) were kept for subsequent analyses (n=9,382 genes). To identify significantly differentially methylated genes (DMGs), each gene was analyzed with a general linear model (glm) with the following equation: *glm(matrix(c(meth, unmeth), ncol=2) ∼ group).* Each position contained two data columns: ‘meth’ (number of methylated reads) and ‘unmeth’ (number of unmethylated reads). ANOVA statistical tests were used to determine statistically significant DMGs. CpG loci methylation level was calculated as the number of methylated reads divided by the number of total reads per position (%). Principal component analyses were performed with the prcomp function in base R to calculate principal components and PCA plots were generated with the R package ggplot2 (v3.4.2; Wickham 2016). Heatmaps with mean loci percent methylation per gene was generated using heatmap.2 function from gplots2 package (v3.1.3) based on a calculated z-score ((x-μ)/σ) and annotated by sample and ploidy group.

### Functional Enrichment Analysis

Whereas initial filtering was conducted to ensure robust data (e.g., >5x coverage of a CpG found in all samples, and >5 CpGs in a gene) it is possible to obtain genes with unmethylated CpGs, or zero % methylation for a gene. To ensure that functional interpretation of methylation patterns was not dominated by these genes with extremely low levels of methylation and to focus both on weakly methylated and heavily methylated genes which can differ in environmental responsiveness (Dixon et al., 2014), functional analyses were conducted separately for DMGs with mean CpG methylation levels <10% and >10%. Genes were clustered by their methylation levels using hierarchical clustering based on a distance matrix of *z*-scores calculated from percent methylation per gene. The protein sequences of the resulting clusters were analyzed in STRING (*Pocillopora damicornis* STRING reference; STRING v12.0; Szklarczyk et al., 2023) to identify significantly enriched Gene Ontology functions, Reactome and KEGG pathways, and UniProt, Pfam, SMART, and InterPro protein families. Enriched terms were then filtered to high confidence-interaction scores (0.7) and grouped by pairwise similarity ≥ 0.8 (i.e., terms that are functionally redundant will be grouped together) labeled by STRING database for visualization. Additionally, to identify functional categories associated with the DMGs, the number of genes per Cluster of Orthologous Group (COG, Galperin et al., 2025) were calculated for each cluster.

### Gene expression and DNA methylation comparison analysis

Gene expression counts matrix was filtered so that genes were retained for analysis if present in the number of samples equal to the lowest group sample size (15) with the function pOverA from the genefilter package (v1.78.0; Gentleman et al., 2026; *pOverA* proportion=0.294, counts=10). The resulting reads counts were VST-normalized with the DESeq2 package (v1.36.0; Love et al., 2014). For every gene with both gene expression counts and DNA methylation data the following calculations were applied: expression counts were log transformed (log10(x) +1), coefficient of variation (CV) was calculated as σ/μ, and inverse CV as 1/CV. ANCOVA and Tukey Post Hoc tests were used to assess significant differences in CpG loci % methylation between ploidy groups and differences in gene expression levels (log_10_ +1) between ploidy groups.

## Results

### Physiological responses

An in-depth analysis of the physiological responses of *P. acuta* to both high temperature and high pCO_2_ conditions during the simulated extended heatwave is described in Strand et al. (2024). In brief, *P. acuta* exposed to high temperatures displayed significantly reduced physiological metrics throughout the exposure and recovery periods, specifically survivorship, color score, endosymbiont density, chlorophyll content, protein content, photosynthetic rate, and respiration rate. In the molecular sample subset used for this study, high temperature drove the significant decrease in color score over time (Time x Temperature p=0.0008; Figure 1C; Supplemental Table S2).

### Gene body DNA methylation and ploidy

There was no separation in gene body methylation patterns by treatment (Figure 2A; PERMANOVA p > 0.05, Supplemental Table S3). However, when ploidy groups were visualized on the PCA, distinct clusters were found (Figure 2B; PERMANOVA p < 0.0001; Supplemental Table S3). Ploidy groups (Diploid, Triploid 1, and Triploid 2) separate on both the PC1 and PC2 axes (Figure 2B). Ploidy by treatment effects were not testable due the lack of knowledge of the presence of differing ploidy in the corals across the samples at the time of initial experimental design (Strand et al., 2024, Chille et al., 2024, Stephens et al., 2023) and thus inadequate sample sizes. In this study, we can robustly investigate DNA methylation across ploidy groups.

**Figure 2.**
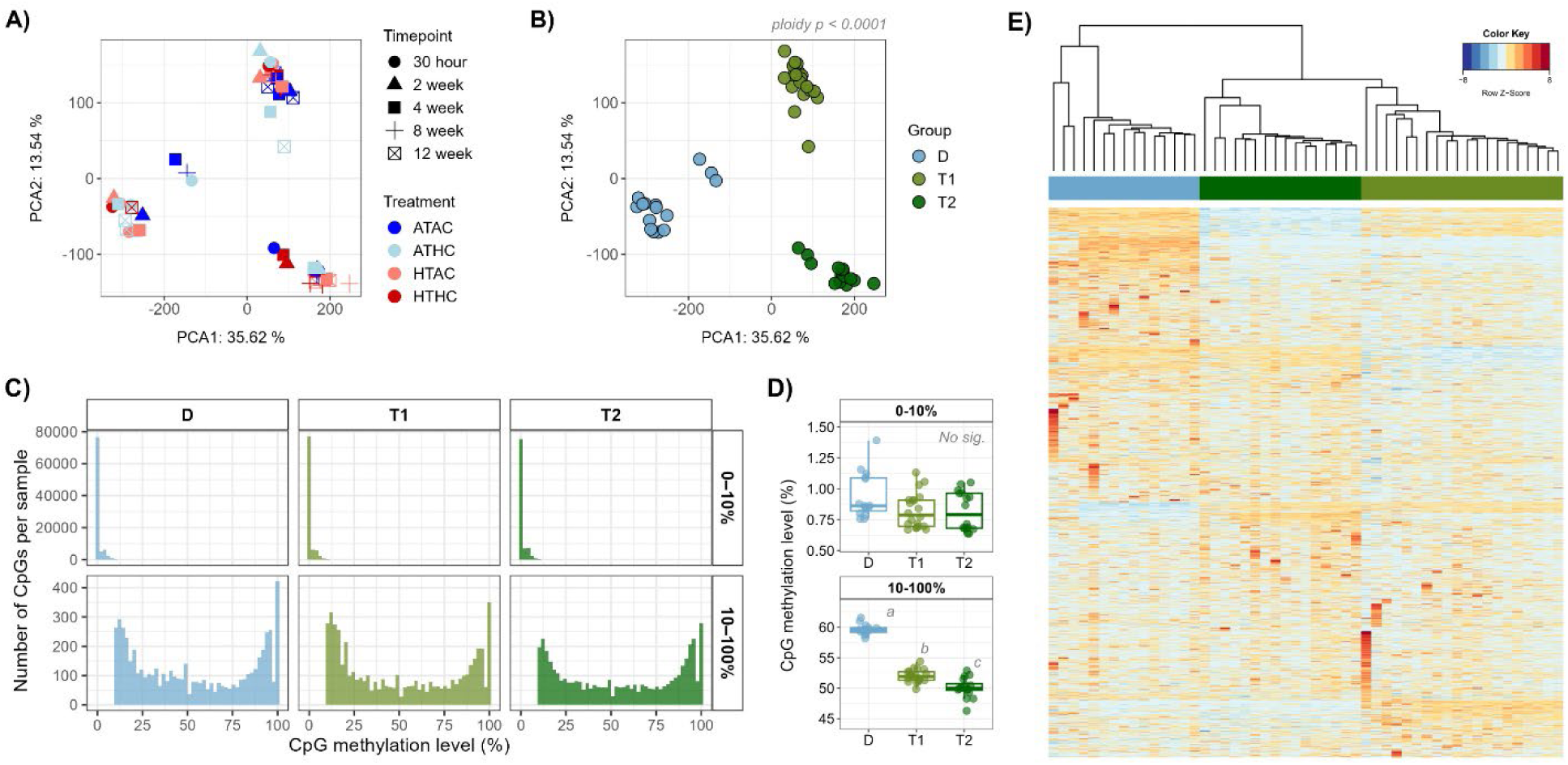
Principal components analysis of mean CpG loci DNA methylation level (%) per gene colored by A) treatment and time point, and B) ploidy group. C) Distribution of CpG loci DNA methylation levels per sample for CpG loci in 0-10% and 10-100% categories. D) Mean CpG loci DNA methylation level (%) per sample for loci in ranges of 0-10% and 10-100%. Significantly differences (p<0.05) in ploidy groups indicated with letters. E) Heatmap of normalized mean DNA methylation levels per gene (*z*-score) from significantly differentially methylated genes (n=3,692 DMGs) in diploids (n=15), triploid 1 (n=20), and triploid 2 (n=16).

The majority of CpG sites within gene bodies exhibited methylation levels <10% and showed a trend for higher methylation in the diploid group compared to the triploids (Figure 2C-D; Supplemental Table S4; p=0.0661). Additionally, among gene body CpGs with methylation >10%, Diploids showed significantly higher mean CpG methylation level than either triploid group (p<0.0001), and Triploid 1 corals displayed higher levels than Triploid 2 corals (Figure 2C-D; p<0.0001). Out of 9,382 genes analyzed, 3,692 genes (39.35%) were significantly differentially methylated between ploidy groups (Figure 2E). In addition to CpG methylation levels (proportion of reads methylated / total reads at each CpG loci), Diploids exhibited higher global DNA methylation (proportion of cytosines methylated / number of CpGs in the genome) than triploid corals (p<0.0001; Supplemental Figure S2G; Supplemental Table S5).

### Function of differentially methylated genes (DMGs)

Genes with average CpG methylation levels >10% (n=903; Figure 3) were analyzed separately from those with <10% (n=2,788; Figure 4). This avoids low levels of methylation difference dominating functional signals and separates the quantitative and functional analyses between genes that are weakly methylated and thus more environmentally responsive from those that are more heavily methylated, comprising stably expressed housekeeping genes (Dixon et al., 2014).

**Figure 3.**
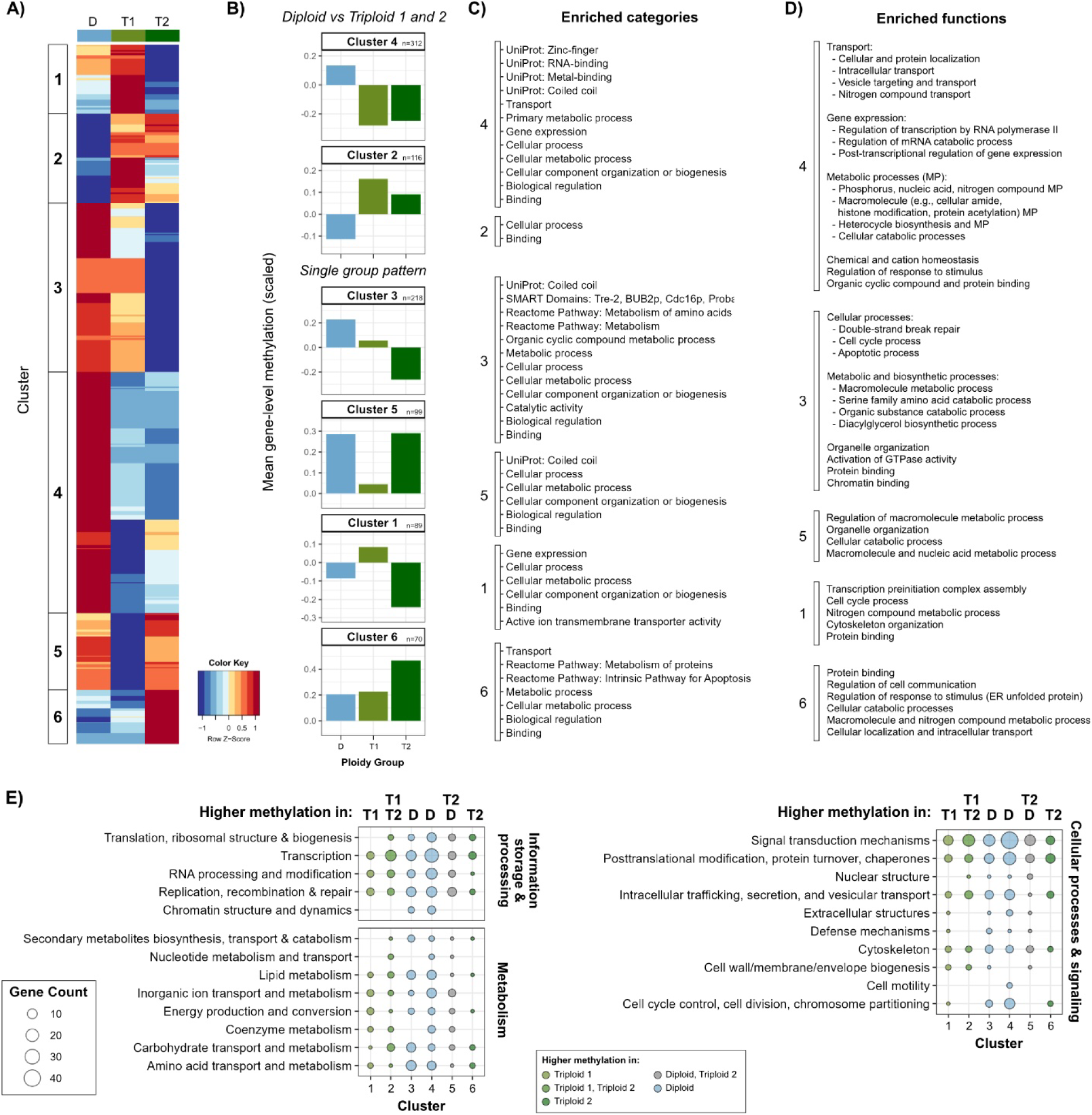
Significantly differentially methylated genes (DMGs) with mean CpG-level >10% (n=903 genes). A) Heatmap of gene body methylation (columns) clustered by methylation patterns across ploidy group (rows, *z*-score value of the mean per ploidy group). B) Scaled mean methylation level per gene, colored by direction of change (e.g., light blue indicates higher methylation in diploids). Gene counts for each cluster are shown above the corresponding plot. C) Enriched functional categories from STRING, including Gene Ontology (GO) Biological Process (BP) and Molecular Function (MF), UniProt, SMART, and Reactome Pathways. D) Enriched functional BP and MF terms within categories. E) Number of genes per Cluster of Orthologous Groups (COG) term from the reference GFF file annotation. Each gene is assigned to a COG term based on the predicted function of its protein(s). Point size reflects gene count. The left y-axis lists COG terms; the right y-axis lists their corresponding category names.

**Figure 4.**
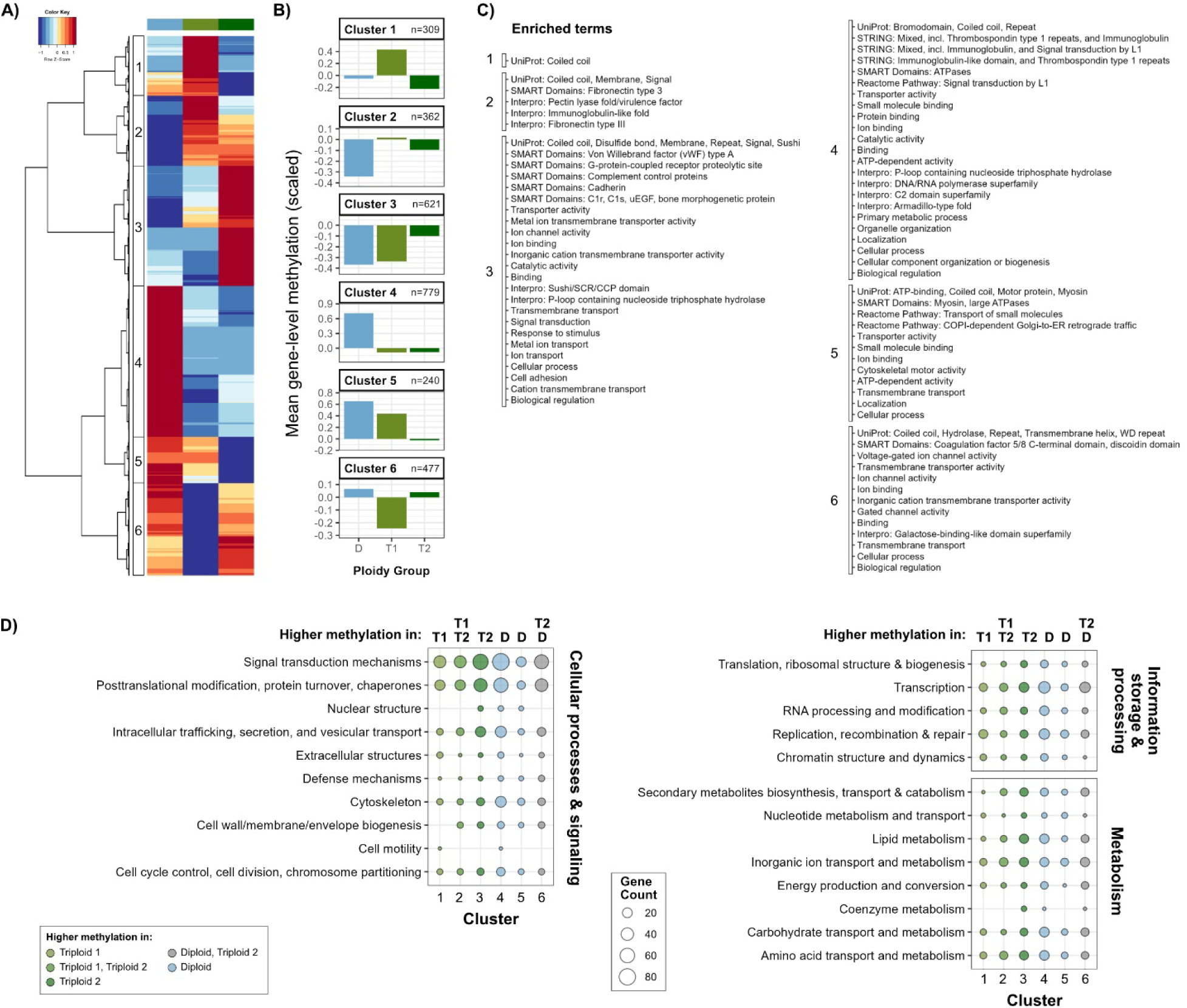
Genes with mean gene-level CpG methylation <10% (n=2,788). A) Heatmap of gene level methylation patterns (rows) across ploidy group (columns). Six clusters (1-6) identified by hierarchical clustering using a distance matrix. B) Scaled mean methylation level per gene, colored by direction of change (e.g., light blue indicates higher methylation in diploids). Gene counts for each cluster are shown above the corresponding plot. C) Functional annotation of clusters 1-6 grouped by term origin (e.g., Gene Ontology [GO], UniProt). Terms are ordered by Normalized Gene Ratio (log-transformed +2) which is defined as the number of genes enriched divided by the total number of genes included in each term. Point size reflects the number of genes associated with each term.

### Genes with mean CpG methylation >10%

Within genes with CpG Methylation >10% (n=903), six clusters of genes emerged based on methylation level (Figure 3A-B; Supplemental Table S6). Cluster 1 (n=89 genes), Cluster 2 (n=116 genes), and Cluster 6 (n=70 genes) displayed higher levels of methylation in one or both Triploid groups (Figure 3A-B). Cluster 3 (n=218 genes) and Cluster 4 (n=312 genes) contained higher methylation in Diploid corals, whereas Cluster 5 (n=99 genes) showed significantly higher methylation in Triploid 2 and Diploid corals. Most genes (n=530 genes; 58.69%) held elevated levels of methylation in diploid corals compared to both Triploid 1 and Triploid 2 corals.

Cluster 1, with the highest methylation levels in Triploid 1 corals, contained 29 significantly enriched terms related to protein binding, active ion transmembrane transporter activity, microtubule cytoskeleton organization, nitrogen compound metabolic process, regulation of cell cycle, and transcription preinitiation complex assembly (Figure 3C-D). These Cluster 1 DMGs are involved in protein-containing complexes such as transcription factor II D (TFIID), RNA polymerase II holoenzyme, target of rapamycin complex 2 (TORC2), and vacuolar proton-transporting V-type ATPase as well as the microtubule cytoskeleton and centrioles (Supplemental Figure S4A). Cluster 2, with highest methylation levels in both Triploid 1 and 2 corals, contained 15 enriched terms related to cellular processes and binding (Figure 3C) that are located in the nucleus as well as cytoplasmic vesicles, lipid droplets, and nuclear protein-containing complexes like RNA polymerase II transcription regulator and core mediators (Supplemental Figure S4A). Cluster 6, with highest methylation levels in Triploid 2 corals, contained 25 enriched terms related to protein binding as well as metabolic processes like regulation of protein catabolism, nitrogen compound metabolism, and positive regulation of endoplasmic reticulum unfolded protein responses. Triploid 2 corals also displayed higher methylation on genes related to cell communication like regulation of response to stimulus and regulation of transport, and protein metabolism and apoptosis pathways (Figure 3C-D). These DMGs are in the cytosol, protein-containing complexes, and intracellular endomembrane system (Supplemental Figure S4A).

Clusters 3 and 4 are characterized by high methylation levels in Diploid corals, with 52 and 95 terms, respectively. Cluster 3 contained genes related to binding, specifically protein binding and chromatin binding, and catalytic activity as well as positive regulation of metabolism, cellular processes, and organization of organelles and cellular components. Impacted biosynthetic and metabolic processes include cellular macromolecule metabolism, organic cyclic compound metabolism, serine family amino acid catabolism (and amino acid metabolism pathways), and diacylglycerol biosynthesis. Cell cycle, apoptotic, and double-strand break repair processes were also enriched along with activation of GTPase activity (Figure 3C-D). TBC (a.k.a., Tre-2/Bub2/Cdc16) protein domains, which activate GTPase, were also identified as significantly enriched. These DMGs were concentrated intracellularly in the cytoplasm, specifically the cytosol, cytoskeleton, cell leading edge, neuron projection, and somatodendritic compartments as well as the in the nucleus, specifically in the nucleoplasm, nuclear chromosomes, chromatin, DNA packaging complex, and switch/sucrose non-fermenting (SWI/SNF) superfamily-type complexes (Supplemental Figure S4A). Additionally, these DMGs were involved in intracellular protein-containing complexes like catalytic, transferase, and transferring phosphorus-containing groups. Similarly, in Cluster 4, directionality cellular metabolic processes were enriched such as organonitrogen compound biosynthesis, cellular nitrogen compound biosynthesis, and RNA metabolism (Figure 3C-D). Macromolecule modifications like histone modifications and protein acetylation were enriched along with gene expression processes including positive regulation of transcription via RNA polymerase II, transcription elongation from RNA polymerase II promoter, and post-transcription regulation of mRNA catabolism. Additionally, transport and cellular localization functions were enriched, including vesicle targeting, protein transport, and nitrogen compound transport. Within biological regulation, response to stimulus was enriched and within chemical homeostasis, cation homeostasis was enriched. Cluster 4 DMGs were localized throughout the cell in the cytosol, cytoskeleton, nucleus, membrane-bound and intracellular organelles (e.g., mitochondria, Golgi apparatus, vesicles, endomembrane system), and protein-containing complexes like nuclear protein-containing, methyltransferase, ribonucleoprotein, and chromatin remodeling (e.g., SWI/SNF superfamily, INO80-type) complexes (Supplemental Figure S4A).

Finally, Cluster 5 displayed higher levels of methylation in Triploid 2 and Diploid corals and contained 25 significantly enriched terms (Figure 3C-D). These terms were dominated by cellular processes such as binding, positive regulation of catabolism, organelle organization, and regulation of nucleobase-containing compound metabolism. DMGs were involved in the microtubule cytoskeleton, nucleotide-excision repair complexes, and both non-membrane and membrane bound organelles (Supplemental Figure S4A).

In the cluster of orthologous group (COG) terms, all 6 clusters contained genes in all three main categories: information storage and processing, metabolism, and cellular processes and signaling (Figure 3E). Notably, only clusters with higher methylation in Diploid corals (Clusters 3-4) contained genes related to chromatin structure and dynamics and these same clusters contained a higher number of genes related to cell cycle control, cell division, and chromosome partitioning. There were no functional COG terms that only appeared in Triploid dominated clusters.

### Genes with mean CpG methylation <10%

Within genes with CpG Methylation <10% (n=2,788 genes; Supplemental Table S7), six clusters of genes emerged based on methylation levels (Supplemental Figure S4A-B). Cluster 1 (n=309 genes), Cluster 2 (n=362 genes), and Cluster 3 (n=621 genes) displayed higher levels of methylation in one or both Triploid groups (Figure 4). Cluster 4 (n=779 genes) and Cluster 5 (n=240 genes) contained higher methylation in Diploid corals, whereas Cluster 6 (n=477 genes) showed significantly higher methylation in Triploid 2 and Diploid corals. Despite a higher number of genes per cluster compared to >10% CpG methylation genes, they yielded a similar number of enriched terms, suggesting either limited functional annotation or insufficiently consistent patterns to drive enrichment.

Cluster 1, with the highest methylation levels in Triploid 1 corals, contained five enriched terms that all described localized DMG products in intracellular and cellular anatomical entities and proteins with coiled coil structural motifs (Figure 4C; Supplemental Figure S4B). Cluster 2 displayed elevated methylation in both Triploid 1 and 2 corals with eight enriched terms related membrane-associated proteins and proteins with coiled coil structural motifs. InterPro annotation identified extracellular and receptor-like domain architecture, including Fibronectin type III, Immunoglobulin-like fold, and pectin lyase fold/virulence factor (Figure 4C; Supplemental Figure S4B). Cluster 3 genes contained higher methylation levels in Triploid 2 only, with 34 enriched terms related to cellular processes like biological regulation, response to stimulus (e.g., signal transduction), transmembrane transport (e.g., cation transmembrane transport, metal ion transport), and homophilic cell adhesion via plasma membrane adhesion molecules (Figure 4C; Supplemental Figure S4B). DMGs in Cluster 3 were also enriched for ion binding, ion channel activity, metal ion transmembrane transporter activity, and hydrolase activity. Products of these DMGs were enriched at the plasma membrane and containing protein domains associated with membrane localization and signaling, including coiled-coil, Sushi/SCR/CCP, cadherin repeat, GPCR proteolytic site, Von Willebrand factor (vWF) type A, and P-loop containing nucleoside triphosphate hydrolases.

Clusters 4 and 5 were characterized by elevated methylation levels in Diploid corals. Cluster 4 contained 57 terms enriched for organelle organization, localization, primary metabolic processes, and binding (e.g., protein, ion, ATP, heterocyclic compounds). Similarly, catalytic activity acting on a protein and ATP-dependent activity as well as transporter activity were enriched (Figure 4C; Supplemental Figure S4B). DMG products were enriched in regions associated with cellular anatomical entities like extracellular regions, cell periphery/junction, and the membrane as well intracellular entities within the cytoplasm like the microtubule cytoskeleton, microtubule organizing center, supramolecular fiber (Supplemental Figure S4B). Additionally, organelles (e.g., nucleus, peroxisome) and complexes such as nuclear protein-containing and catalytic complex regions were enriched. Enriched protein domain architectures were related to ATP handling and enzymatic activity (e.g., P-loop nucleoside triphosphate hydrolase [NTPase], ATPases associated with a variety of cellular activities), protein-protein interaction scaffolds (e.g., coiled-coil, repeat-containing proteins, armadillo-type fold), chromatin regulation (e.g., bromodomain), calcium/lipid dependent signaling (C2 domain superfamily, bromodomain), and DNA/RNA polymerase superfamily. Other signaling functions involved included immunoglobulin-like and thrombospondin type-1 repeat proteins, and L1 cell adhesion molecular (L1-CAM) signal transduction (Figure 4C; Supplemental Figure S4B). Cluster 5 contained 25 terms with similarly enriched functions related to localization and transmembrane transport, cytoskeletal motor activity, ATP-dependent activity, and ion, organic cyclic compound, and adenyl ribonucleotide binding (Figure 4C; Supplemental Figure S4B). Protein enrichment provides additional evidence for ATP-driven cytoskeletal motor proteins with terms like motor protein, myosin, large ATPases, ATP-binding, and coiled coil domains. Finally, enriched reactome pathways included coat protein I (COPI) dependent Golgi-to-ER retrograde traffic and transport of small molecules (Figure 4C; Supplemental Figure S4B).

Cluster 6 showed elevated methylation levels in Diploid and Triploid 2 corals, with 26 enriched terms related to transmembrane transport, specifically inorganic cation transmembrane transporter activity, and ion binding and channel activity, specifically gated channel activity and voltage-gated ion channel activity. Enriched membrane proteins included transmembrane helix, WD repeat, repeat/coiled coil architecture, and hydrolase that are used for functions like channel assembly or gating regulation. Additionally, galactose-binding-like domain superfamily and discoidin (factor 5/8 C-terminal) domains were enriched (Figure 4C).

Overall, although the annotation is less comprehensive for genes with lower levels of methylation, distinct patterns between ploidy groups still emerged. In summary, Triploid methylation was higher (Clusters 1-3) for functions related to cell-surface communication and signal transduction. Particularly from Cluster 3, which is specific to Triploid 2 corals and showed the strongest signal of membrane-specific transport, sensing, and signaling. Genes with higher methylation in Diploids (Clusters 4-5) converged on more intracellular processes like ATP enzymatic machinery, chromatin and transcriptional regulation, and localization in the cytoskeleton, cytoplasm, and protein-containing complexes.

### Gene expression of epigenetic features

Of the 313 epigenetic machinery genes identified, 66 were significantly differentially expressed between ploidy groups (21.09%; Figure 5; Supplemental Table S9). Among genes that differed significantly from diploids, 28 of 51 were more highly expressed in triploid 1 corals, whereas 32 of 58 were more highly expressed in triploid 2 corals. Triploids showed higher expression of genes related to histone modifications like histone methyltransferases and histone phosphorylation as well as general demethylase and acetyltransferases. Expression of genes related to the epitranscriptome, such as rRNA methyltransferase and tRNA methyltransferase, were more evenly distributed between diploid and triploid corals, with neither group exhibiting predominantly higher expression.

**Figure 5.**
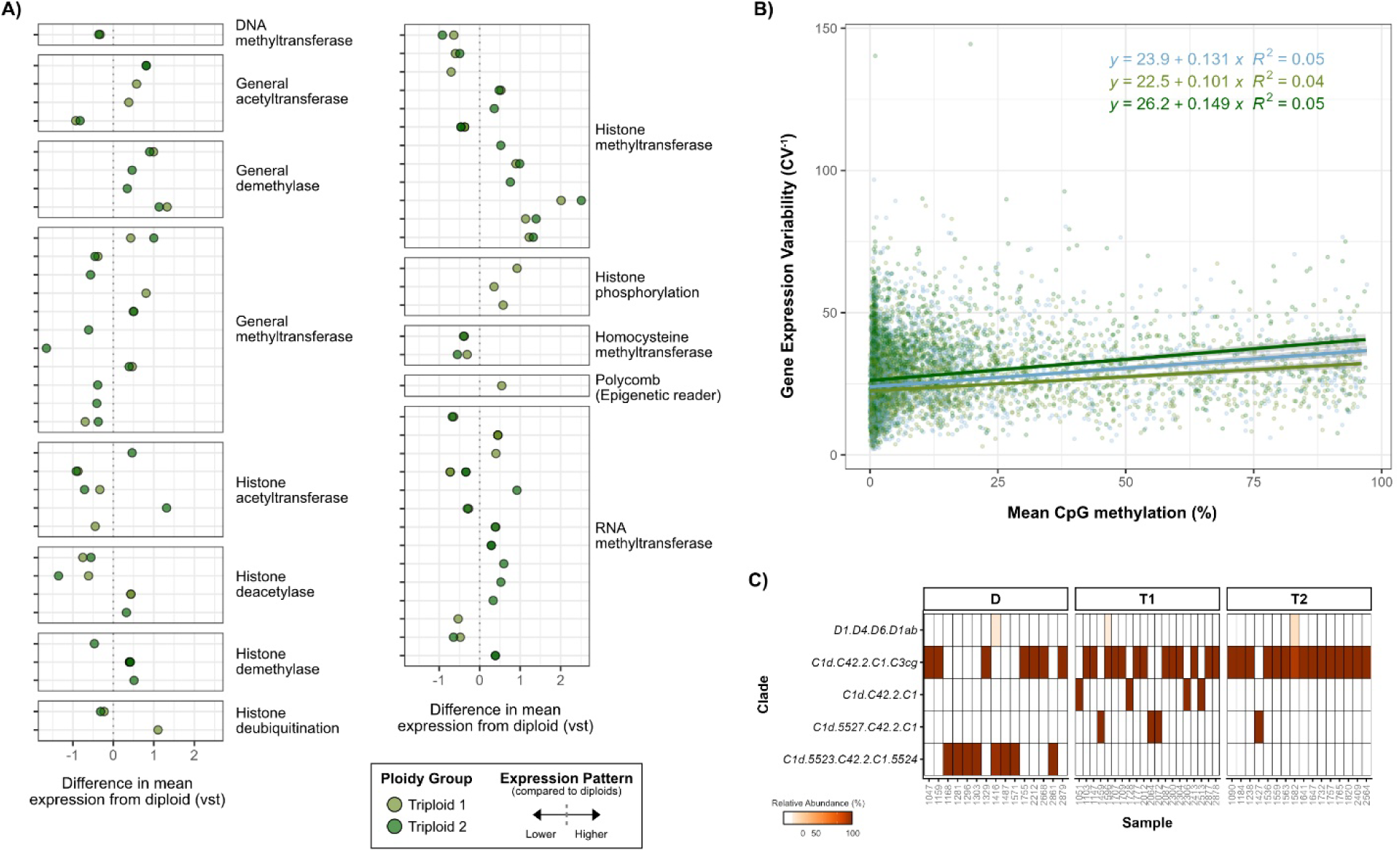
Epigenetic regulation and symbiont composition across ploidy groups. A) Triploid expression patterns compared to diploids for the significantly differentially expressed epigenetic machinery genes (n=66 out of 191 total genes; 34.55%). Only significant interactions of T1 vs. D and T2 vs. D are depicted for each gene (row). Diploid mean expression levels (vst) were subtracted from triploid 1 and 2 means to calculate difference in mean expression on the x-axis. Therefore, the diploid mean value is 0, represented by the dotted grey line. A positive value indicates higher expression of that gene in either T1 or T2. Genes are grouped by function (e.g., deacetylase). B) Gene expression (counts vst normalized) as a function of CpG loci % methylation per gene. Higher inverse (CV^-1^) values indicate lower gene expression variability. C) Relative abundance (%) of Symbiodiniaceae ‘Type Profiles’ from ITS2 sequencing by ploidy group. Relative abundance percentage value is indicated by red-orange gradient color scale (darker the orange = higher the abundance). ‘Type Profile’ indicated on the y-axis.

### Ploidy and gene expression variability

Out of the 3,692 significantly differentially methylated genes (DMGs), 2,952 genes were found in both DNA methylation and gene expression (RNASeq) datasets. Overall, gene expression levels display a slight but significant increase as gene body methylation (CpG loci % methylation p < 0.0001) increases, but there were no significant differences between ploidy groups (Supplemental Figure S5; Supplemental Table S8). However, each ploidy group displays significantly different gene expression variability patterns, with Triploidy 2 exhibiting the lowest CV and Triploidy 1 exhibiting the highest CV (ploidy p < 0.0001; Figure 5B; Supplemental Table S8). Additionally, gene expression variability (CV) significantly decreases with increasing gene body methylation (CpG loci % methylation) (methylation p < 0.0001; Figure 5B; Supplemental Table S8).

### Polyploidy and endosymbiont community composition

All *P. acuta* fragments were dominated by ITS2 Symbiont Type Profiles with majority sequences from *Cladocopium spp.* (LaJeunesse et al., 2018): ‘C1d’ and ‘C42.2’ (Figure 5C). Most individuals were 100% composed of one *Cladocopium* Type Profile. Symbiodiniaceae community compositions were, however, significantly different by ploidy group (p=0.001; Supplemental Table S10). Diploid corals harbored 100% of either *Cladocopium* Type Profile ‘C1d/C42.2-C1-C3cg’ or ‘C1d-5523-C42.2-C1-5524’. In contrast, Triploid corals harbored either ‘C1d-C42.2-C1’ or ‘C1d-5527-C42.2-C1’, in addition to Type Profile ‘C1d/C42.2-C1-C3cg’. While both triploid groups shared a predominant clade C symbiont profile, Triploid 1 corals exhibited more frequent occurrences of alternative clade C profiles.

## Discussion

Corals and other environmentally sensitive sessile marine invertebrates are acclimatizing and adapting to a changing climate via epigenetic and genetic mechanisms that underpin their phenotype (Putnam 2021). Epigenetic mechanisms, although environmentally responsive, are influenced by standing genetic variation (Mansoor et al., 2026), particularly in highly differentiated genetic structures as found in polyploidy, which has been demonstrated in insects (Glastad et al., 2014), plants (Tomczyk et al., 2022), oysters (Sun et al., 2022; Jiang et al., 2016) and here in our work. Diploid corals exhibited both elevated global and gene body methylation levels, demonstrating genetic effects on methylation. While gene expression dosage compensation due to increased genetic material suggests methylation should be higher in triploids, energetic challenges exist to maintain regulatory marks on increased amounts of DNA. Therefore, triploids may be specific in their methylation targeting key functions and/or may be using multiple epigenetic mechanisms for regulation of gene expression. Furthermore, differences in organismal performance between diploid and triploid *P. acuta* may be influenced by triploid lineage-specific factors (Johnston et al., 2026), including time since polyploidization and symbiont strain specificity, yet the underlying mechanisms remain unresolved. As corals face increasingly frequent and extreme environmental stress (Oliver et al., 2021, Duarte et al., 2025), understanding the drivers of acclimatization mechanisms, such as the interaction of genetic and epigenetic features, remains critical.

### Ploidy drives genomic remodeling with effects on DNA methylation

Our data show differential DNA methylation patterns between diploid and triploid groups as well as within triploid groups, suggesting that methylation patterns reflect distinct ploidy lineages. It was initially suggested from ∼120 samples using RNAseq data that the polyploidy of *P. acuta* in Kāneʻohe Bay was likely derived from several autopolyploidy events caused by either self-fertilized prior to sexual fertilization, or one of the two gametes that self-fertilized provided two closely related sets of alleles (Stephens et al., 2023). Subsequently, broader genetic analyses of >300 samples with RAD sequencing provided multiple lines of evidence of allopolyploidy via hybridization between *P. acuta* and *P. damicornis* (Johnston et al., 2026). Given the greater weight of evidence for allopolyploidy (Johnston et al., 2026), it is less likely that the main divergence in our triploid groups was due to the type of polyploidization, and more likely that the triploid groups may have been initiated at different times or spread at different rates throughout Kāneʻohe Bay via clonal versus sexual reproduction which is variable in Pocilloporids (e.g., Yeoh and Dai 2010, Combosch and Vollmer 2013), leading to distinct DNA methylation patterns between these Triploid groups. Hybridization results in greater genomic change than does autopolyploidy, thus we expect greater differences in DNA methylation between diploid and triploids (Comai 2005).

Polyploids can display broad changes in DNA methylation as gene regulatory dosage compensation effects (Zhang et al., 2015), but the direction and functional significance of these relationships appear to be ploidy context dependent. Other polyploid organisms also display an inverse relationship between ploidy and DNA methylation, with diploid oysters showing higher methylation than their triploid counterparts (Sun et al., 2022). In triploid oysters, lower DNA methylation was associated with triploid infertility via changes in regulation of genes within metabolic and signaling pathways (Sun et al., 2022). In insects, haploid male fire ants had elevated DNA methylation compared to diploid males in housekeeping genes (e.g., cellular processes, Glastad et al., 2014). In plants, differential methylation patterns have been documented in hexaploid and diploid wheat strains. When hexaploid wheat returned to a diploid-like state following genome separation, its methylation patterns shifted towards those observed in diploids (Yuan et al., 2020). These combined studies support that DNA methylation patterns are highly linked to, and likely a consequence of, polyploid state. Therefore, epigenetic remodeling with potential consequences for expression regulation and organismal phenotype should be studied in the context of the biology and environmental stressors of the taxa of interest.

It is thought in plant and animal taxa that due to duplication of genes in a polyploid genome, regulation is essential for controlling genome stability and gene dosage effects (Salmon and Ainouche 2010; Wertheim et al., 2013). Considering this, we expected that triploids would contain higher DNA methylation levels to enable gene expression dosage compensation within these larger genomes. Our results are, however, counter to this idea, whereby, diploid corals exhibited elevated global methylation levels (i.e., proportion of cytosines methylated in CpG contexts) and gene body CpG methylation (i.e., proportion of reads methylated at each CpG locus). This inverse correlation of ploidy and extent of DNA methylation was significant specifically in more heavily methylated genes (Figure 2), which are typically thought of as house-keeping genes that are constitutively expressed (Sarda et al., 2012; Hunt et al., 2010). This suggests that instead of compensating for an overall dosage effect due to the amount of genetic material, triploids have less methylation driven regulation that could be targeted in more specific ways.

### Functional consequences of differential DNA methylation patterns

Across high (>10%) and low (<10%) methylation levels, diploids preferentially methylated genes associated with five main categories: cellular structure and organization (e.g., skeletal and organelle organization, chromosome organization), genome regulation and maintenance (e.g., transcriptional regulation, histone modifications, DNA repair), metabolism (e.g., biosynthesis, ATP-dependent activity), intracellular transport (e.g., vesicle trafficking, transmembrane transport), and cellular signaling and homeostasis (e.g., apoptosis, response to stimulus). Notably, only diploids contained DMGs associated with COG terms chromatin structure and dynamics, and cell cycle control, cell division, and chromosome partitioning. Diploid DMGs were also associated with a larger set of cellular locations, whereas triploid-enriched DMGs were concentrated in cytosolic and endomembrane contexts. Particularly in the functions with higher levels of methylation, many “housekeeping” functions were enriched (e.g., metabolism, cellular organization). It has been demonstrated in multiple coral species (Dixon and Matz 2022, Dimond and Roberts 2016) that genes can be grouped in general function by methylation level, with “environmentally responsive genes” having lower methylation associated with higher responsiveness, more variable regulation, or more dynamic regulation. In contrast, “housekeeping genes” tend to have higher methylation, providing more consistent regulation and less variation in expression (Dixon and Matz 2022, Dimond and Roberts 2016). Given that the natural state of *P. acuta* is diploid, this likely reflects the biological demands associated with cellular maintenance and metabolic function required daily in this environment.

Across high (>10%) and low (<10%) methylation levels, triploids preferentially methylate genes associated with six main categories: gene expression and transcriptional regulation, metabolism and protein homeostasis (e.g., protein catabolism, TORC2 signaling, nitrogen metabolism), ion transport and membrane regulation, cell signaling and environmental response (signal transduction, stimulus response), cellular structure and adhesion (e.g., centriole formulation, cytoskeletal organization), and cell cycle regulation and apoptosis (e.g., cellular growth). Together, these enrichment patterns suggest triploid corals more tightly regulating cell cycle, cell growth, and environmental responses. These findings align with recent studies of this polyploidy system in Kāneʻohe Bay, where Johnston et al. (2026) found that triploid *P. acuta* individuals exhibited higher growth rates, but succumbed to thermal stress faster than diploids. Increased growth rates in triploids are seen in other marine invertebrates such as triploid sea cucumbers (Han et al., 2021; Xie et al., 2022) and triploid oysters (Garnier-Géré et al., 2002; Wadsworth et al., 2019) with aquaculture systems artificially inducing polyploidy to yield desirable growth traits (Zhou and Gui 2017). To deal with both internal and external stressors, triploid corals may be regulated differently across both housekeeping and environmentally responsive genes in a more targeted fashion given the energetic constraints on methylating 1.5X more genetic material.

### Energetic demands for higher levels of DNA methylation

Invertebrate DNA methylation is thought to be a regulatory mechanism that targets gene bodies (Sarda et al., 2012; Roberts and Gavery 2012). However, maintaining and creating DNA methylation marks on a genome is energetically expensive, requiring the activity of several enzymes and their metabolite cofactors, ATP, and functional signal transduction pathways (Wallace and Fan 2010; Eirin-Lopez and Putnam 2019). Given the genomic changes associated with triploidy in *P. acuta* (Stephens et al., 2023), triploids would need to use more energy than diploids to maintain equivalent levels of genome regulation via DNA methylation for 1.5x genetic content. Reef building corals, including *P. acuta*, rely on nutritional symbiosis that support >90% of the daily energetic and metabolic demand via photosymbiont generated and translocated carbon (Muscatine et al., 1984, Davy et al., 2012). *P. acuta* samples from this study were all dominated by algal endosymbionts from *Cladocopium spp.,* (Strand et al., 2024), but showed strain specific differences between diploids and triploids. The ploidy clades hosted several strains of *Cladocopium spp.*, with most individuals containing a single strain. However, Triploid 1 corals were the only group to host strain *C1d.C42.2.C1*. Some coral hosts can simultaneously host many genera of Symbiodiniaceae as “generalists”, whereas others act as “specialists” to only host a particular species (LaJeunesse et al., 2003, Putnam et al., 2012). Fine-scale symbiont specificity has been documented in several coral genera and can occur in response to host microenvironments (Smith et al., 2017; Howells et al., 2020). Given that *Pocillopora spp.* acquire endosymbionts from maternal sources via vertical transmission (Magalon et al., 2007) and little symbiont shuffling occurs within this genus in response to environmental stimuli (Strand et al., 2024; McGinley et al., 2012), these fine-scale host-specific symbiotic lineages are likely to persist in polyploidy groups, potentially resulting in speciation with reproductive isolation between ploidies (Thornhill et al., 2014). Polyploidy can alter phenotype, particularly in ways that enhance mutualistic relationships in plants (Forrester and Ashman 2018). We know from the Hawaiian coral *Montipora capitata* that *Cladocopium* and *Durusdinium* show differences in translocation (Allen-Waller and Barott 2023), but there are not yet strain level analyses of *Cladocopium* species for *P. acuta*.

Whereas symbiont specificity may be a consequence of polyploidy and of symbiont transmission strategies, it is unclear if diploid and triploid *P. acuta* individuals have an inherent difference in energetic sources that could alter levels of DNA methylation. Changes in symbiont communities have been seen to trigger differential methylation patterns in the coral *Montastraea cavernosa* (Rodriguez-Casariego et al., 2022). Regardless of resources, triploids likely have an energetic constraint relative to the amount of DNA that needs to be regulated, which we hypothesize resulted in the observed depletion in global and gene body methylation patterns. We also hypothesize that triploids employ a targeted methylation approach, concentrating epigenetic investment on fewer and potentially more specific pathways, as described above or triploids use epigenetic mechanisms other than DNA methylation or in combination with DNA methylation.

### Alternative epigenetic mechanisms for gene regulation in triploids

The greater need for gene regulation (Comai 2005) is potentially controlled by, but not limited to, DNA methylation patterns in triploids (Glastad et al., 2014). Higher methylation levels have regulatory capacity (Sarda et al., 2012; Roberts and Gavery 2012), resulting in decreased gene expression variability in invertebrates (Liew et al., 2018). However, this study found that Triploid 2 corals exhibited the lowest gene expression variability with the lowest DNA methylation levels, suggesting alternative mechanisms are responsible for this regulation. Other epigenetic mechanisms may be involved in this gene regulation, such as histone modifications and non-coding RNA (Eirin-Lopez and Putnam 2019; Bollati and Baccarelli 2010). In this study, most differentially expressed epigenetic machinery genes were related to histone modification, demethylase, and acetyltransferase activity, suggesting other major epigenetic modifications allow control of this process. In other systems like polyploid plants, coordinated histone modification changes (Han et al., 2022) as well as reversible histone acetylation changes (Chen and Tian 2007) may stabilize the genome. Histone modifications in tandem with DNA methylation changes may also provide protection against mutational decay in duplicated genes, allowing both copies to be preserved for eventual natural selection (Madlung and Wendel 2013). Although invertebrate epigenetic patterns differ from those in plants in both distribution and abundance, histone modifications may serve as a gene regulation mechanism across a larger genome.

### Both diploid and triploid corals succumb to future thermal stress scenarios

Despite the significant effects of polyploidy on population structure (Stephens et al., 2023), gene expression (Chille et al., 2024), and DNA methylation patterns (this study), all *P. acuta* samples experienced severe physiological decline when exposed to simulated heatwave and ocean acidification conditions for two months (Strand et al., 2024). Because this study was not originally designed to test the impact of polyploidy on environmental response, we are limited to interpreting the overall physiological pattern seen in Strand et al. (2024). However, recently, Johnston et al. (2026) found that triploid corals from Kāneʻohe Bay exhibited more rapid and greater mortality when exposed to thermal stress. Although polyploidy may give rise to more genomic variation and therefore diversity within a population, which can be adaptive (Van de Peer et al., 2017; Anatskaya and Vinogradov 2022), our data and Johnston et al. (2026) suggest that ultimately *P. acuta* as a species may be too sensitive to climate change stressors for polyploidy structure diversity and potential DNA methylation pattern differences to offset these stressors.

## Conclusions and Future Research Needs

Polyploidy was recently discovered within *P. acuta* populations that dominate Kāneʻohe Bay, Oʻahu, Hawaiʻi, with triploid individuals making up ∼60% of the population (Stephens et al., 2023; Johnston et al., 2026). Although morphologically identical, triploid and diploid corals exhibit stark population structure (Stephens et al., 2023), gene expression (Chille et al., 2024), and DNA methylation patterns (this study). Diploids contain higher levels of global DNA methylation and CpG loci-specific percent methylation than triploid counterparts. Likely constrained by energetic demands required for methylation, triploid corals may employ a targeted methylation approach, prioritizing functions like cellular growth and environmental stress response, or utilizing additional epigenetic mechanisms like histone modifications in addition to DNA methylation to combat the increased amount of genetic material. Like other marine invertebrates, polyploidy in *P. acuta* increases growth rate, but can decrease survival in increased temperatures (Johnston et al., 2026). Regardless of ploidy state, *P. acuta* is vulnerable to future ocean temperature and acidification conditions (Strand et al., 2024). Moving forward, uncoupling genetic versus epigenetic influences on phenotype variation will be critical to understanding how organisms acclimatize to their changing environments.

## Contributions

HMP, DB, and ES designed the experiment. HMP, ES, and KW completed the experiment and sampling in the field. ES completed laboratory work. ES, EC, and TS analyzed the data. ES and HMP wrote the manuscript. All authors commented on and approved of the final manuscript.

## Acknowledgements

As guests, we recognize and give thanks for the land and water resources of the ‘āina and the traditional owners of the land, kānaka ‘ōiwi, on which this experimental work was conducted in on Moku o Loʻe in the Kāneʻohe Ahupua‘a and the islands of Hawai‘i. We would also like to acknowledge the faculty and staff of the Hawaiʻi Institute of Marine Biology for hosting us to conduct the experiment on Moku o Loʻe, and Chris Suchoki and Adam Helbig for assistance with field work. The authors acknowledge computational resources and support from the URI Center for Computational Research. This work was supported by the USDA National Institute of Food and Agriculture, Hatch Formula project accession numbers 1017848 and NJ01180, and the National Science Foundation Award number 1756623 to HMP and 1756616 to DB.

---

**Supplemental Figure S1.**
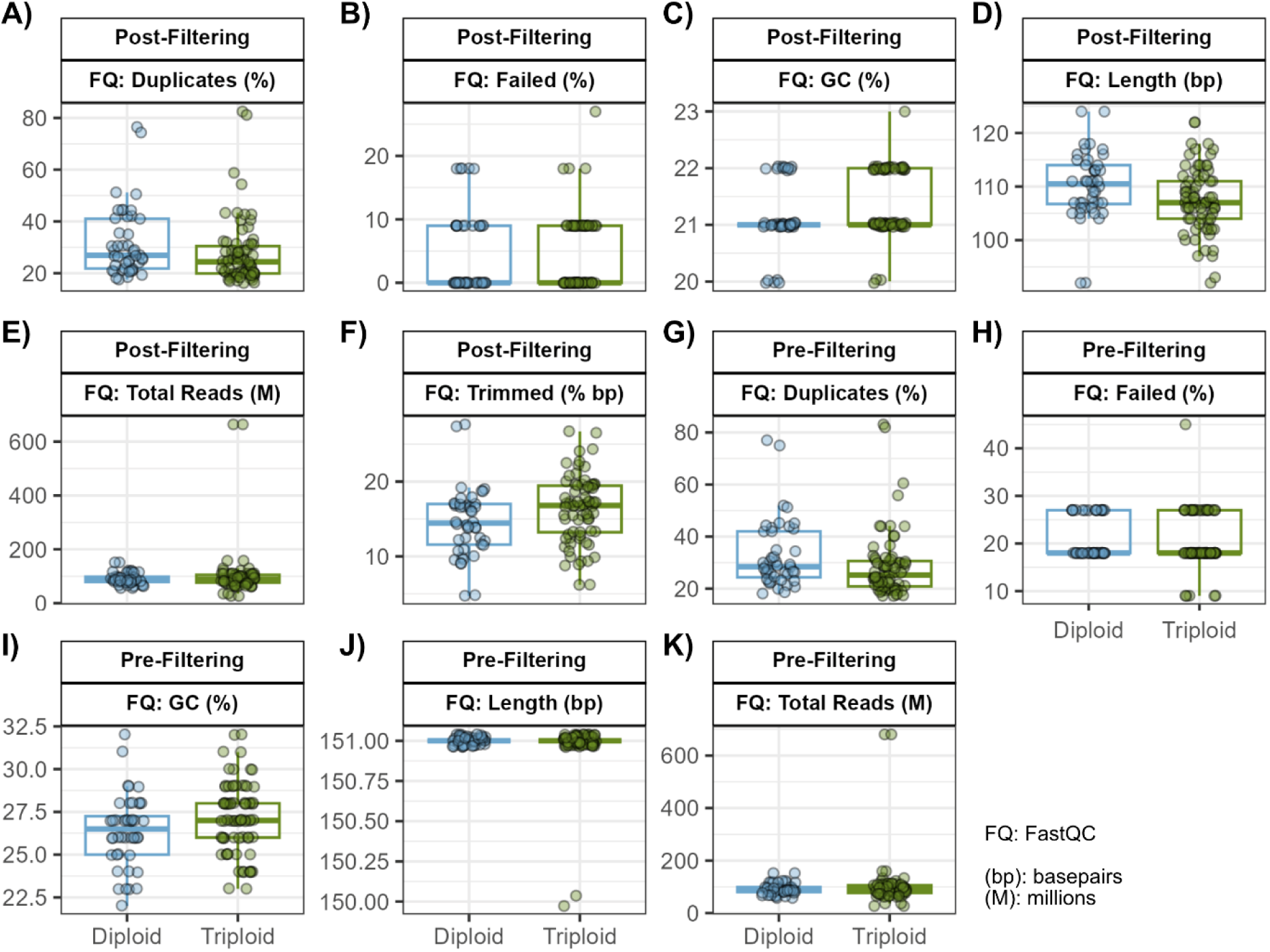
Cutadapt and fastqc results by ploidy group denoted by color: diploid (blue; n=22) and triploid samples (green; n=37). A) Post-filtering FastQC (FQ) percentage of duplicate reads. B) Post-filtering FastQC (FQ) percentage of reads that failed filtering. C) Post-filtering FastQC (FQ) percent of GC content. D) Post-filtering FastQC (FQ) average read length (bp). E) Post-filtering FastQC (FQ) total number of reads (millions). F) Post-filtering FastQC (FQ) percentage of trimmed reads (% bp). G) Pre-filtering FastQC (FQ) percentage of duplicate reads. H) Pre-filtering FastQC (FQ) percentage of reads that failed filtering. I) Pre-filtering FastQC (FQ) percent of GC content. J) Pre-filtering average read length (bp). K) Pre-filtering FastQC (FQ) total number of reads (millions).

**Supplemental Figure S2.**
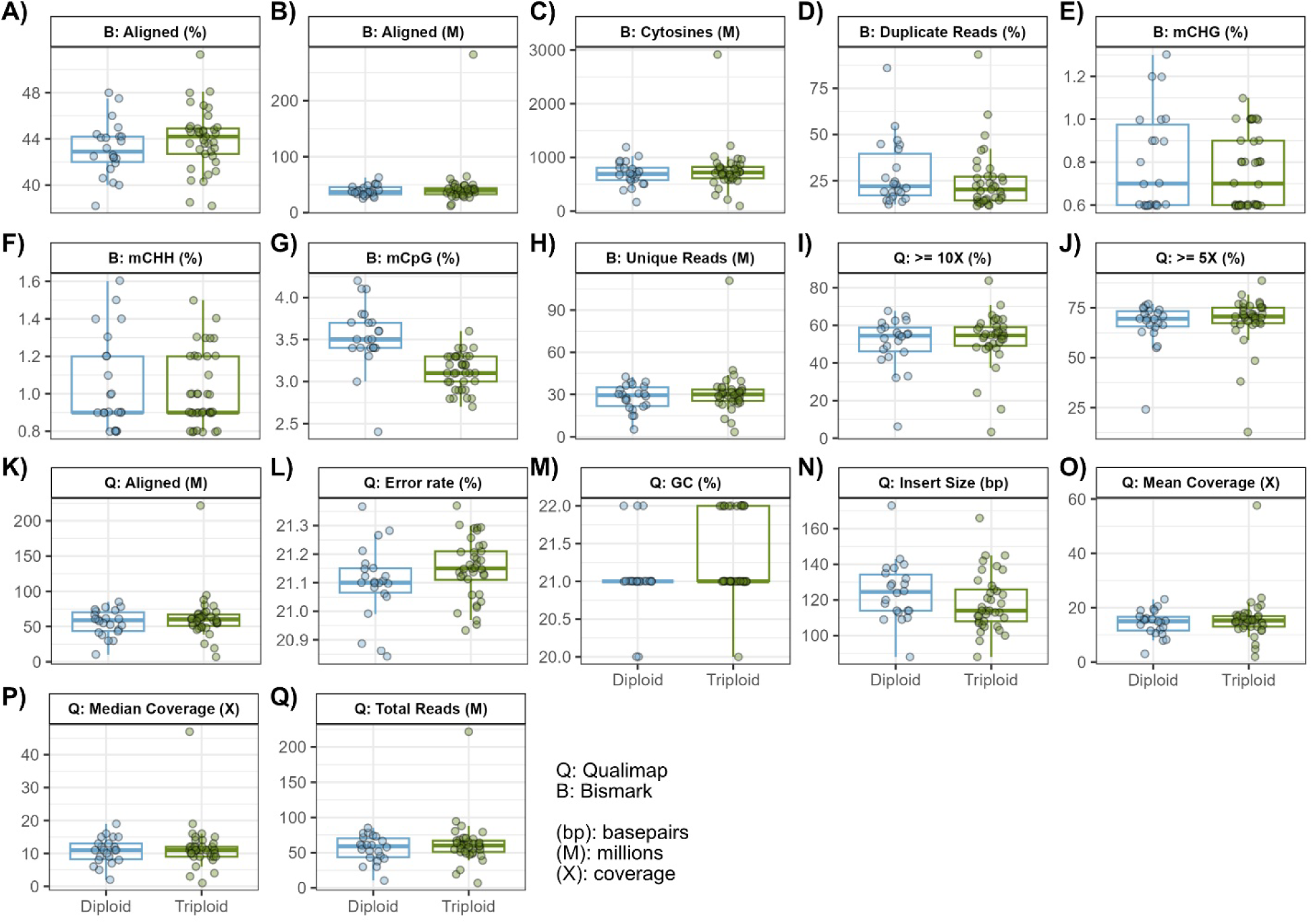
Bismark and qualimap quality results by ploidy group denoted by color: diploid (blue; n=22) and triploid samples (green; n=37). A) Bismark percent aligned sequences. B) Bismark total aligned sequences (counts in millions). C) Bismark number of cytosine analyzed (millions). D) Bismark percentage of duplicate reads. E) Bismark percentage of methylation on CHG regions. F) Bismark percentage of methylation on CHH regions. G) Bismark percentage of cytosines methylated in CpG context. H) Bismark number of unique reads (millions). I) Qualimap percentage of reads above 10X coverage. J) Qualimap percentage of reads above 5X coverage. K) Qualimap number of aligned reads (millions). L) Qualimap error rate percentage. M) Qualimap percentage of GC content. N) Qualimap insert size average length (bp). O) Qualimap mean coverage (X). P) Qualimap Median coverage (X) Q) Qualimap total number of reads (millions).

**Supplemental Figure S3.**
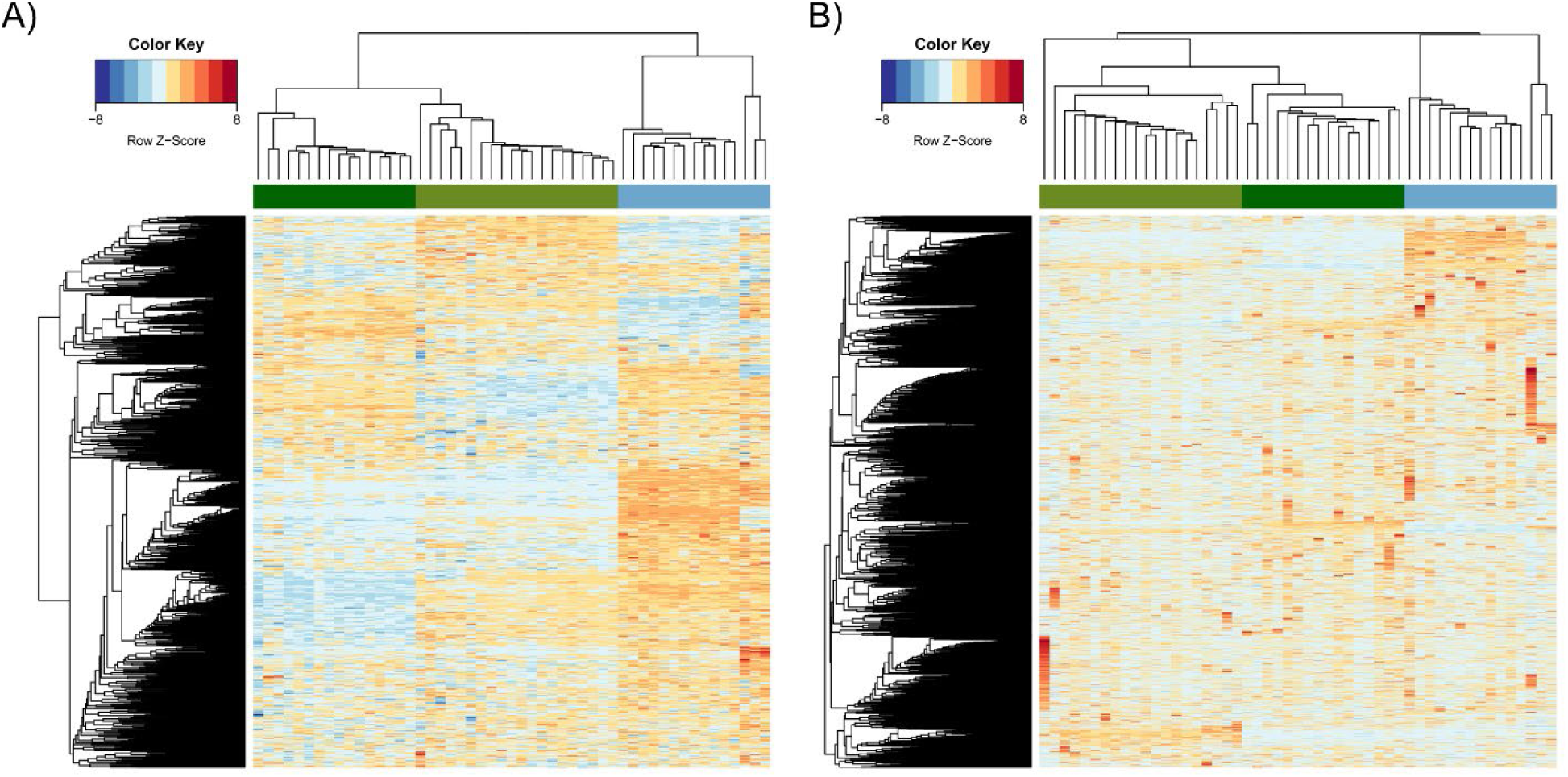
Significantly differentially methylated genes plotted by individuals. A) Genes with mean >10% (n=903 genes) and B) genes with mean <10% (n=2,788) from DMGs (3,692 genes total).

**Supplemental Figure S4.**
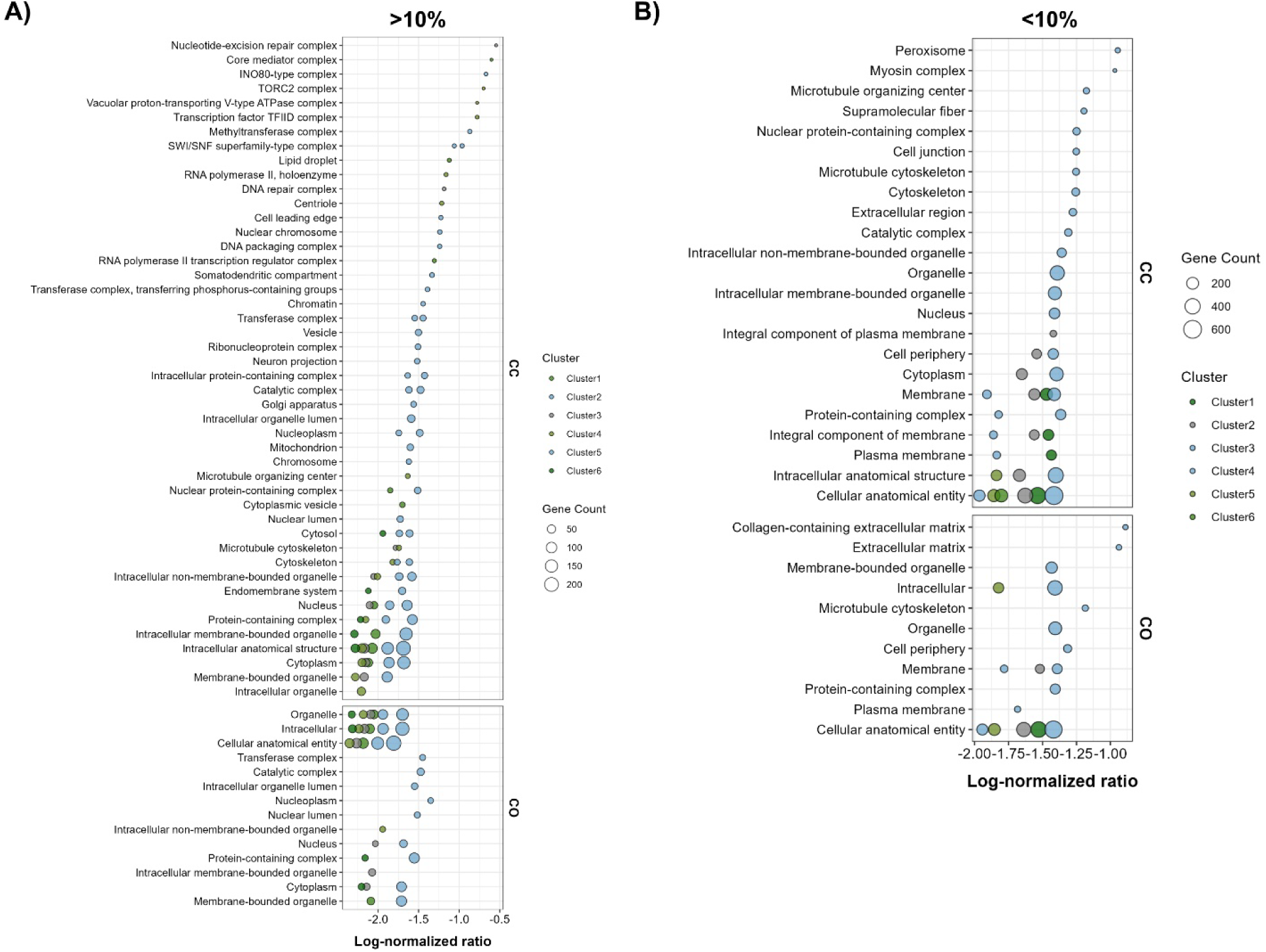
Significantly enriched functional terms from differential methylated genes (DMGs) in Cellular Component (CC) and Compartments (CO) categories, representing the location in the cell of DMGs. A) Terms from genes with mean CpG level methylation (%) >10 (n=903). B) Terms from genes with mean CpG level methylation (%) <10 (n=2,788).

**Supplemental Figure S5.**
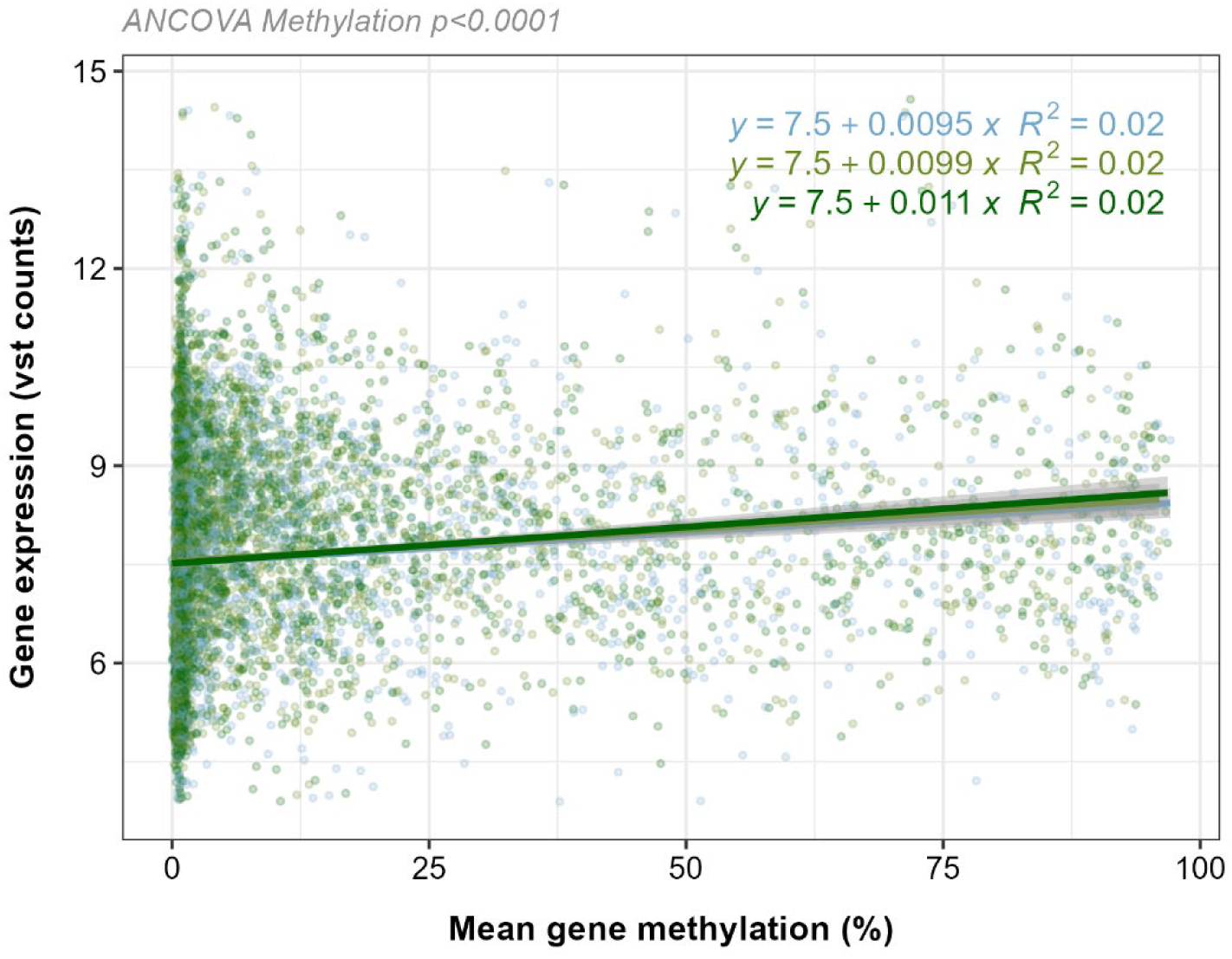
Gene expression (counts vst normalized) as a function of CpG loci % methylation per gene. 2,952 genes (out of 3,692) had both gene expression and DNA methylation data present for significantly differentially methylated genes. Color indicates the ploidy group and each point represents a gene. ANCOVA statistics significant outputs labeled in gray text.

## References

1. Abbott, E., Loockerman, C., & Matz, M. V. (2024). Modifications to gene body methylation do not alter gene expression plasticity in a reef-building coral. Evolutionary Applications, 17(2), e13662. 10.1111/eva.13662

2. Abrego, D., Ulstrup, K. E., Willis, B. L., & Van Oppen, M. J. H. (2008). Species–specific interactions between algal endosymbionts and coral hosts define their bleaching response to heat and light stress. Proceedings of the Royal Society B: Biological Sciences, 275(1648), 2273–2282. 10.1098/rspb.2008.0180

3. Adrian-Kalchhauser, I., Sultan, S. E., Shama, L. N. S., Spence-Jones, H., Tiso, S., Keller Valsecchi, C. I., & Weissing, F. J. (2020). Understanding “Non-genetic” Inheritance: Insights from Molecular-Evolutionary Crosstalk. Trends in Ecology & Evolution, 35(12), 1078–1089. 10.1016/j.tree.2020.08.011

4. Ainsworth, T. D., Heron, S. F., Ortiz, J. C., Mumby, P. J., Grech, A., Ogawa, D., Eakin, C. M., & Leggat, W. (2016). Climate change disables coral bleaching protection on the Great Barrier Reef. Science, 352(6283), 338–342. 10.1126/science.aac7125

5. Allen-Waller, L., & Barott, K. L. (2023). Symbiotic dinoflagellates divert energy away from mutualism during coral bleaching recovery. Symbiosis, 89(2), 173–186. 10.1007/s13199-023-00901-3

6. Anatskaya, O. V., & Vinogradov, A. E. (2022). Polyploidy as a Fundamental Phenomenon in Evolution, Development, Adaptation and Diseases. International Journal of Molecular Sciences, 23(7), 3542. 10.3390/ijms23073542

7. Anneberg, T. J., O’Neill, E. M., Ashman, T., & Turcotte, M. M. (2023). Polyploidy impacts population growth and competition with diploids: Multigenerational experiments reveal key life-history trade-offs. New Phytologist, 238(3), 1294–1304. 10.1111/nph.18794

8. Bhattacharya, D., Nandi, S., Chille, E. E., Arroyo, M., & Stephens, T. G. (2026). The Host Coral Bleaching Response Viewed Through the Lens of Multi-Omics: Multi-Omics Provides the Tools to Understand the Complex Molecular Basis of Coral Bleaching, Which Can Aid Conservation Efforts. BioEssays, 48(1), e70110. 10.1002/bies.70110

9. Bollati, V., & Baccarelli, A. (2010). Environmental epigenetics. Heredity, 105(1), 105–112. 10.1038/hdy.2010.2

10. Bourne, D. G., Morrow, K. M., & Webster, N. S. (2016). Insights into the Coral Microbiome: Underpinning the Health and Resilience of Reef Ecosystems. Annual Review of Microbiology, 70(1), 317–340. 10.1146/annurev-micro-102215-095440

11. Brander, L. M., Van Beukering, P., & Cesar, H. S. J. (2007). The recreational value of coral reefs: A meta-analysis. Ecological Economics, 63(1), 209–218. 10.1016/j.ecolecon.2006.11.002

12. Brandl, S. J., Rasher, D. B., Côté, I. M., Casey, J. M., Darling, E. S., Lefcheck, J. S., & Duffy, J. E. (2019). Coral reef ecosystem functioning: Eight core processes and the role of biodiversity. Frontiers in Ecology and the Environment, 17(8), 445–454. 10.1002/fee.2088

13. Brown, B. E. (1997). Coral bleaching: Causes and consequences. Coral Reefs, 16(0), S129–S138. 10.1007/s003380050249

14. Brown, B. E., Dunne, R. P., Goodson, M. S., & Douglas, A. E. (2000). Bleaching patterns in reef corals. Nature, 404(6774), 142–143. 10.1038/35004657

15. Buerger, P., Alvarez-Roa, C., Coppin, C. W., Pearce, S. L., Chakravarti, L. J., Oakeshott, J. G., Edwards, O. R., & Van Oppen, M. J. H. (2020). Heat-evolved microalgal symbionts increase coral bleaching tolerance. Science Advances, 6(20), eaba2498. 10.1126/sciadv.aba2498

16. Chen, Z. J., & Tian, L. (2007). Roles of dynamic and reversible histone acetylation in plant development and polyploidy. Biochimica et Biophysica Acta (BBA) - Gene Structure and Expression, 1769(5–6), 295–307. 10.1016/j.bbaexp.2007.04.007

17. Chille, E. E., Stephens, T. G., Misri, D., Strand, E. L., Putnam, H. M., & Bhattacharya, D. (2024). Gene expression response under thermal stress in two Hawaiian corals is dominated by ploidy and genotype. Ecology and Evolution, 14(7), e70037. 10.1002/ece3.70037

18. Comai, L. (2005). The advantages and disadvantages of being polyploid. Nature Reviews Genetics, 6(11), 836–846. 10.1038/nrg1711

19. Combosch, D. J., & Vollmer, S. V. (2013). Mixed asexual and sexual reproduction in the Indo-Pacific reef coral *Pocillopora damicornis*. Ecology and Evolution, 3(10), 3379–3387. 10.1002/ece3.721

20. Davy, S. K., Allemand, D., & Weis, V. M. (2012). Cell Biology of Cnidarian-Dinoflagellate Symbiosis. Microbiology and Molecular Biology Reviews, 76(2), 229–261. 10.1128/MMBR.05014-11

21. Dilworth, J., Caruso, C., Kahkejian, V. A., Baker, A. C., & Drury, C. (2021). Host genotype and stable differences in algal symbiont communities explain patterns of thermal stress response of *Montipora capitata* following thermal pre-exposure and across multiple bleaching events. Coral Reefs, 40(1), 151–163. 10.1007/s00338-020-02024-3

22. Dimond, J. L., Gamblewood, S. K., & Roberts, S. B. (2017). Genetic and epigenetic insight into morphospecies in a reef coral. Molecular Ecology, 26(19), 5031–5042. 10.1111/mec.14252

23. Dimond, J. L., & Roberts, S. B. (2016). Germline DNA methylation in reef corals: Patterns and potential roles in response to environmental change. Molecular Ecology, 25(8), 1895– 1904. 10.1111/mec.13414

24. Dixon, G. B., Bay, L. K., & Matz, M. V. (2014). Bimodal signatures of germline methylation are linked with gene expression plasticity in the coral *Acropora millepora*. BMC Genomics, 15(1), 1109. 10.1186/1471-2164-15-1109

25. Dixon, G. B., Bay, L. K., & Matz, M. V. (2016). Evolutionary Consequences of DNA Methylation in a Basal Metazoan. Molecular Biology and Evolution, 33(9), 2285–2293. 10.1093/molbev/msw100

26. Dixon, G., & Matz, M. (2022). Changes in gene body methylation do not correlate with changes in gene expression in Anthozoa or Hexapoda. BMC Genomics, 23(1), 234. 10.1186/s12864-022-08474-z

27. Drury, C. (2020). Resilience in reef-building corals: The ecological and evolutionary importance of the host response to thermal stress. Molecular Ecology, 29(3), 448–465. 10.1111/mec.15337

28. Duarte, C. M., Blythe, J., Devlin, M. J., Hilmi, N., Klein, S. G., Schaffelke, B., Suggett, D. J., Tawake, A., & Obura, D. O. (2025). Layering solutions to conserve tropical coral reefs in crisis. Nature Reviews Biodiversity, 1(12), 788–805. 10.1038/s44358-025-00106-0

29. Durante, M. K., Baums, I. B., Williams, D. E., Vohsen, S., & Kemp, D. W. (2019). What drives phenotypic divergence among coral clonemates of *Acropora palmata*? Molecular Ecology, 28(13), 3208–3224. 10.1111/mec.15140

30. Durinck, S., Spellman, P. T., Birney, E., & Huber, W. (2009). Mapping identifiers for the integration of genomic datasets with the R/Bioconductor package biomaRt. Nature Protocols, 4(8), 1184–1191. 10.1038/nprot.2009.97

31. Edmunds, P. J., Gates, R. D., & Gleason, D. F. (2003). The tissue composition of *Montastraea franksi* during a natural bleaching event in the Florida Keys. Coral Reefs, 22(1), 54–62. 10.1007/s00338-003-0278-5

32. Eirin-Lopez, J. M., & Putnam, H. M. (2019). Marine Environmental Epigenetics. Annual Review of Marine Science, 11(1), 335–368. 10.1146/annurev-marine-010318-095114

33. Ewels, P. A., Peltzer, A., Fillinger, S., Patel, H., Alneberg, J., Wilm, A., Garcia, M. U., Di Tommaso, P., & Nahnsen, S. (2020). The nf-core framework for community-curated bioinformatics pipelines. Nature Biotechnology, 38(3), 276–278. 10.1038/s41587-020-0439-x

34. Ewels, P., Magnusson, M., Lundin, S., & Käller, M. (2016). MultiQC: Summarize analysis results for multiple tools and samples in a single report. Bioinformatics, 32(19), 3047– 3048. 10.1093/bioinformatics/btw354

35. Fellous, A., & Shama, L. N. S. (2019). Genome Survey of Chromatin-Modifying Enzymes in Threespine Stickleback: A Crucial Epigenetic Toolkit for Adaptation? Frontiers in Marine Science, 6, 721. 10.3389/fmars.2019.00721

36. Forrester, N. J., & Ashman, T.-L. (2018). The direct effects of plant polyploidy on the legume–rhizobia mutualism. Annals of Botany, 121(2), 209–220. 10.1093/aob/mcx121

37. Galperin, M. Y., Vera Alvarez, R., Karamycheva, S., Makarova, K. S., Wolf, Y. I., Landsman, D., & Koonin, E. V. (2025). COG database update 2024. Nucleic Acids Research, 53(D1), D356–D363. 10.1093/nar/gkae983

38. Garnier-Géré, P. H., Naciri-Graven, Y., Bougrier, S., Magoulas, A., Héral, M., Kotoulas, G., Hawkins, A., & Gérard, A. (2002). Influences of triploidy, parentage and genetic diversity on growth of the Pacific oyster *Crassostrea gigas* reared in contrasting natural environments. Molecular Ecology, 11(8), 1499–1514. 10.1046/j.1365-294X.2002.01531.x

39. Gavery, M. R., & Roberts, S. B. (2010). DNA methylation patterns provide insight into epigenetic regulation in the Pacific oyster (*Crassostrea gigas*). BMC Genomics, 11(1), 483. 10.1186/1471-2164-11-483

40. Gavery, M. R., & Roberts, S. B. (2013). Predominant intragenic methylation is associated with gene expression characteristics in a bivalve mollusc. PeerJ, 1, e215. 10.7717/peerj.215

41. Gentleman R, Carey V, Huber W, Hahne F (2026). genefilter: genefilter: methods for filtering genes from high-throughput experiments. doi:10.18129/B9.bioc.genefilter. R package version 1.96.0, https://bioconductor.org/packages/genefilter.

42. Glastad, K. M., Hunt, B. G., Yi, S. V., & Goodisman, M. A. D. (2014). Epigenetic inheritance and genome regulation: Is DNA methylation linked to ploidy in haplodiploid insects? Proceedings of the Royal Society B: Biological Sciences, 281(1785), 20140411. 10.1098/rspb.2014.0411

43. Goldman, M. A., LoVerde, P. T., & Chrisman, C. L. (1983). Hybrid origin of polyploidy in freshwater snails of the genus *Bulinus* (Mollusca: Planorbidae). Evolution, 37(3), 592–600. 10.1111/j.1558-5646.1983.tb05576.x

44. Hackerott, S., Virdis, F., Flood, P. J., Souto, D. G., Paez, W., & Eirin-Lopez, J. M. (2023). Relationships between phenotypic plasticity and epigenetic variation in two Caribbean *Acropora* corals. Molecular Ecology, 32(17), 4814–4828. 10.1111/mec.17072

45. Han, J., Lopez-Arredondo, D., Yu, G., Wang, Y., Wang, B., Wall, S. B., Zhang, X., Fang, H., Barragán-Rosillo, A. C., Pan, X., Jiang, Y., Chen, J., Zhang, H., Zhou, B.-L., Herrera-Estrella, L., Zhang, B., & Wang, K. (2022). Genome-wide chromatin accessibility analysis unveils open chromatin convergent evolution during polyploidization in cotton. Proceedings of the National Academy of Sciences, 119(44), e2209743119. 10.1073/pnas.2209743119

46. Han, L., Sun, Y., Cao, Y., Gao, P., Quan, Z., Chang, Y., & Ding, J. (2021). Analysis of the gene transcription patterns and DNA methylation characteristics of triploid sea cucumbers (*Apostichopus japonicus*). Scientific Reports, 11(1), 7564. 10.1038/s41598-021-87278-9

47. Harris, D. L., Rovere, A., Casella, E., Power, H., Canavesio, R., Collin, A., Pomeroy, A., Webster, J. M., & Parravicini, V. (2018). Coral reef structural complexity provides important coastal protection from waves under rising sea levels. Science Advances, 4(2), eaao4350. 10.1126/sciadv.aao4350

48. Helgoe, J., Davy, S. K., Weis, V. M., & Rodriguez-Lanetty, M. (2024). Triggers, cascades, and endpoints: Connecting the dots of coral bleaching mechanisms. Biological Reviews, 99(3), 715–752. 10.1111/brv.13042

49. Howells, E. J., Bauman, A. G., Vaughan, G. O., Hume, B. C. C., Voolstra, C. R., & Burt, J. A. (2020). Corals in the hottest reefs in the world exhibit symbiont fidelity not flexibility. Molecular Ecology, 29(5), 899–911. 10.1111/mec.15372

50. Howells, E. J., Beltran, V. H., Larsen, N. W., Bay, L. K., Willis, B. L., & Van Oppen, M. J. H. (2012). Coral thermal tolerance shaped by local adaptation of photosymbionts. Nature Climate Change, 2(2), 116–120. 10.1038/nclimate1330

51. Hume, B. C. C., Smith, E. G., Ziegler, M., Warrington, H. J. M., Burt, J. A., LaJeunesse, T. C., Wiedenmann, J., & Voolstra, C. R. (2019). SymPortal: A novel analytical framework and platform for coral algal symbiont next-generation sequencing *ITS2* profiling. Molecular Ecology Resources, 19(4), 1063–1080. 10.1111/1755-0998.13004

52. Hunt, B. G., Brisson, J. A., Yi, S. V., & Goodisman, M. A. D. (2010). Functional Conservation of DNA Methylation in the Pea Aphid and the Honeybee. Genome Biology and Evolution, 2, 719–728. 10.1093/gbe/evq057

53. Jiang, Q., Li, Q., Yu, H., & Kong, L. (2016). Inheritance and Variation of Genomic DNA Methylation in Diploid and Triploid Pacific Oyster (*Crassostrea gigas*). Marine Biotechnology, 18(1), 124–132. 10.1007/s10126-015-9674-4

54. Johnson, E. C., & Wong, J. M. (2026). From stress to response: A systematic review of epigenetic pathways underlying gene expression and phenotypic plasticity in aquatic invertebrates. Frontiers in Marine Science, 13, 1767697. 10.3389/fmars.2026.1767697

55. Johnson, K. M., Sirovy, K. A., & Kelly, M. W. (2022). Differential DNA methylation across environments has no effect on gene expression in the eastern oyster. Journal of Animal Ecology, 91(6), 1135–1147. 10.1111/1365-2656.13645

56. Johnston, E. C., Caruso, C., Perez, T., Miller, S., Lau, C., & Drury, C. (2026). Origin and impacts of ploidy variation in the coral *Pocillopora acuta* in Hawai‘i. Molecular Biology and Evolution, 43(8), msag198. 10.1093/molbev/msag198

57. Kenyon, J. (1994). Hybridization and polyploidy in the coral genus Acropora. University of Hawai’i at Manoa.

58. Krämer, W. E., Iglesias-Prieto, R., & Enríquez, S. (2022). Evaluation of the current understanding of the impact of climate change on coral physiology after three decades of experimental research. Communications Biology, 5(1), 1418. 10.1038/s42003-022-04353-1

59. Krueger, F., & Andrews, S. R. (2011). Bismark: A flexible aligner and methylation caller for Bisulfite-Seq applications. Bioinformatics, 27(11), 1571–1572. 10.1093/bioinformatics/btr167

60. LaJeunesse, T. C., Loh, W. K. W., Van Woesik, R., Hoegh-Guldberg, O., Schmidt, G. W., & Fitt, W. K. (2003). Low symbiont diversity in southern Great Barrier Reef corals, relative to those of the Caribbean. Limnology and Oceanography, 48(5), 2046–2054. 10.4319/lo.2003.48.5.2046

61. LaJeunesse, T. C., Parkinson, J. E., Gabrielson, P. W., Jeong, H. J., Reimer, J. D., Voolstra, C. R., & Santos, S. R. (2018). Systematic Revision of Symbiodiniaceae Highlights the Antiquity and Diversity of Coral Endosymbionts. Current Biology, 28(16), 2570–2580.e6. 10.1016/j.cub.2018.07.008

62. LaJeunesse, T., & Trench, R. (2000). Biogeography of two species of Symbiodinium (Freudenthal) inhabiting the intertidal sea anemone Anthopleura elegantissima (Brandt). The Biological Bulletin, 199(2), 126–134. 10.2307/1542872

63. Lesser, M. P. (1997). Oxidative stress causes coral bleaching during exposure to elevated temperatures. Coral Reefs, 16(3), 187–192. 10.1007/s003380050073

64. Li, H. (2011). A statistical framework for SNP calling, mutation discovery, association mapping and population genetical parameter estimation from sequencing data. Bioinformatics, 27(21), 2987–2993. 10.1093/bioinformatics/btr509

65. Liew, Y. J., Zoccola, D., Li, Y., Tambutté, E., Venn, A. A., Michell, C. T., Cui, G., Deutekom, E. S., Kaandorp, J. A., Voolstra, C. R., Forêt, S., Allemand, D., Tambutté, S., & Aranda, M. (2018). Epigenome-associated phenotypic acclimatization to ocean acidification in a reef-building coral. Science Advances, 4(6), eaar8028. 10.1126/sciadv.aar8028

66. Lopez, J. V., Kamel, B., Medina, M., Collins, T., & Baums, I. B. (2019). Multiple Facets of Marine Invertebrate Conservation Genomics. Annual Review of Animal Biosciences, 7(1), 473–497. 10.1146/annurev-animal-020518-115034

67. Love, M. I., Huber, W., & Anders, S. (2014). Moderated estimation of fold change and dispersion for RNA-seq data with DESeq2. Genome Biology, 15(12), 550. 10.1186/s13059-014-0550-8

68. Madlung, A., & Wendel, J. F. (2013). Genetic and Epigenetic Aspects of Polyploid Evolution in Plants. Cytogenetic and Genome Research, 140(2–4), 270–285. 10.1159/000351430

69. Magalon, H., Flot, J.-F., & Baudry, E. (2007). Molecular identification of symbiotic dinoflagellates in Pacific corals in the genus *Pocillopora*. Coral Reefs, 26(3), 551–558. 10.1007/s00338-007-0215-0

70. Mansoor, S., Hackerott, S., Rodriguez-Casariego, J., Garcia-Souto, D., & Eirin-Lopez, J. (2026). Genotype structures DNA methylation variation while acute thermal exposure induces transient changes in the stony coral *Acropora cervicornis*. Gene Reports, 45, 102643. 10.1016/j.genrep.2026.102643

71. Mao, Y. (2020). Genomic insights into hybridization of reef corals. Coral Reefs, 39(1), 61–67. 10.1007/s00338-019-01869-7

72. Martin, M. (2011). Cutadapt removes adapter sequences from high-throughput sequencing reads. EMBnet.Journal, 17(1), 10. 10.14806/ej.17.1.200

73. McGinley, M., Aschaffenburg, M., Pettay, D., Smith, R., LaJeunesse, T., & Warner, M. (2012). Symbiodinium spp. in colonies of eastern Pacific *Pocillopora spp*. are highly stable despite the prevalence of low-abundance background populations. Marine Ecology Progress Series, 462, 1–7. 10.3354/meps09914

74. Mellin, C., Hicks, C. C., Fordham, D. A., Golden, C. D., Kjellevold, M., MacNeil, M. A., Maire, E., Mangubhai, S., Mouillot, D., Nash, K. L., Omukoto, J. O., Robinson, J. P. W., Stuart-Smith, R. D., Zamborain-Mason, J., Edgar, G. J., & Graham, N. A. J. (2022). Safeguarding nutrients from coral reefs under climate change. Nature Ecology & Evolution, 6(12), 1808–1817. 10.1038/s41559-022-01878-w

75. Muscatine, L., Falkowski, P. G., Porter, J. W., & Dubinsky, Z. (1984). Fate of photosynthetic fixed carbon in light- and shade-adapted colonies of the symbiotic coral *Stylophora pistillata*. Proceedings of the Royal Society of London. Series B. Biological Sciences, 222(1227), 181–202. 10.1098/rspb.1984.0058

76. Nandi, S., Stephens, T. G., Chille, E. E., Goyen, S., Bay, L. K., & Bhattacharya, D. (2026). Metaproteome Analysis of Short-Term Thermal Stress in Three Sympatric Coral Species Reveals Divergent Host Responses. Ecology and Evolution, 16(3), e73275. 10.1002/ece3.73275

77. Oliver, E. C. J., Benthuysen, J. A., Darmaraki, S., Donat, M. G., Hobday, A. J., Holbrook, N. J., Schlegel, R. W., & Sen Gupta, A. (2021). Marine Heatwaves. Annual Review of Marine Science, 13(1), 313–342. 10.1146/annurev-marine-032720-095144

78. Patro, R., Duggal, G., Love, M. I., Irizarry, R. A., & Kingsford, C. (2017). Salmon provides fast and bias-aware quantification of transcript expression. Nature Methods, 14(4), 417–419. 10.1038/nmeth.4197

79. Putnam, H. M. (2021). Avenues of reef-building coral acclimatization in response to rapid environmental change. Journal of Experimental Biology, 224(Suppl_1), jeb239319. 10.1242/jeb.239319

80. Putnam, H. M., Davidson, J. M., & Gates, R. D. (2016). Ocean acidification influences host DNA methylation and phenotypic plasticity in environmentally susceptible corals. Evolutionary Applications, 9(9), 1165–1178. 10.1111/eva.12408

81. Putnam, H. M., Stat, M., Pochon, X., & Gates, R. D. (2012). Endosymbiotic flexibility associates with environmental sensitivity in scleractinian corals. Proceedings of the Royal Society B: Biological Sciences, 279(1746), 4352–4361. 10.1098/rspb.2012.1454

82. Qin, Z., Yu, K., Liang, Y., Chen, B., & Huang, X. (2020). Latitudinal variation in reef coral tissue thickness in the South China Sea: Potential linkage with coral tolerance to environmental stress. Science of The Total Environment, 711, 134610. 10.1016/j.scitotenv.2019.134610

83. Quinlan, A. R., & Hall, I. M. (2010). BEDTools: A flexible suite of utilities for comparing genomic features. Bioinformatics, 26(6), 841–842. 10.1093/bioinformatics/btq033

84. Reimer, J. D., Peixoto, R. S., Davies, S. W., Traylor-Knowles, N., Short, M. L., Cabral-Tena, R. A., Burt, J. A., Pessoa, I., Banaszak, A. T., Winters, R. S., Moore, T., Schoepf, V., Kaullysing, D., Calderon-Aguilera, L. E., Wörheide, G., Harding, S., Munbodhe, V., Mayfield, A., Ainsworth, T., … Voolstra, C. R. (2024). The Fourth Global Coral Bleaching Event: Where do we go from here? Coral Reefs, 43(4), 1121–1125. 10.1007/s00338-024-02504-w

85. Roberts, S. B., & Gavery, M. R. (2012). Is There a Relationship between DNA Methylation and Phenotypic Plasticity in Invertebrates? Frontiers in Physiology, 2(116). 10.3389/fphys.2011.00116

86. Rodriguez-Casariego, J. A., Cunning, R., Baker, A. C., & Eirin-Lopez, J. M. (2022). Symbiont shuffling induces differential DNA methylation responses to thermal stress in the coral *Montastraea cavernosa*. Molecular Ecology, 31(2), 588–602. 10.1111/mec.16246

87. Roth, M. S. (2014). The engine of the reef: Photobiology of the coral-algal symbiosis. Frontiers in Microbiology, 5(422). 10.3389/fmicb.2014.00422

88. Salmon, A., & Ainouche, M. L. (2010). Polyploidy and DNA methylation: New tools available. Molecular Ecology, 19(2), 213–215. 10.1111/j.1365-294X.2009.04461.x

89. Sarda, S., Zeng, J., Hunt, B. G., & Yi, S. V. (2012). The Evolution of Invertebrate Gene Body Methylation. Molecular Biology and Evolution, 29(8), 1907–1916. 10.1093/molbev/mss062

90. Schneider, C. A., Rasband, W. S., & Eliceiri, K. W. (2012). NIH Image to ImageJ: 25 years of image analysis. Nature Methods, 9(7), 671–675. 10.1038/nmeth.2089

91. Shan, S., Gitzendanner, M. A., Boatwright, J. L., Spoelhof, J. P., Ethridge, C. L., Ji, L., Liu, X., Soltis, P. S., Schmitz, R. J., & Soltis, D. E. (2024). Genome-wide DNA methylation dynamics following recent polyploidy in the allotetraploid *Tragopogon miscellus* (Asteraceae). New Phytologist, 242(3), 1363–1376. 10.1111/nph.19655

92. Silliman, K., Spencer, L. H., White, S. J., & Roberts, S. B. (2023). Epigenetic and Genetic Population Structure is Coupled in a Marine Invertebrate. Genome Biology and Evolution, 15(2), evad013. 10.1093/gbe/evad013

93. Smith, E. G., Ketchum, R. N., & Burt, J. A. (2017). Host specificity of *Symbiodinium* variants revealed by an ITS2 metahaplotype approach. The ISME Journal, 11(6), 1500– 1503. 10.1038/ismej.2016.206

94. Smith, J. E., Brainard, R., Carter, A., Grillo, S., Edwards, C., Harris, J., Lewis, L., Obura, D., Rohwer, F., Sala, E., Vroom, P. S., & Sandin, S. (2016). Re-evaluating the health of coral reef communities: Baselines and evidence for human impacts across the central Pacific. Proceedings of the Royal Society B: Biological Sciences, 283(1822), 20151985. 10.1098/rspb.2015.1985

95. Stephens, T. G., Lee, J., Jeong, Y., Yoon, H. S., Putnam, H. M., Majerová, E., & Bhattacharya, D. (2022). High-quality genome assemblies from key Hawaiian coral species. GigaScience, 11, giac098. 10.1093/gigascience/giac098

96. Stephens, T. G., Strand, E. L., Putnam, H. M., & Bhattacharya, D. (2023). Ploidy Variation and Its Implications for Reproduction and Population Dynamics in Two Sympatric Hawaiian Coral Species. Genome Biology and Evolution, 15(8), evad149. 10.1093/gbe/evad149

97. Strand, E. L., Wong, K. H., Farraj, A., Gray, S., McMenamin, A., & Putnam, H. M. (2024). Coral species-specific loss and physiological legacy effects are elicited by an extended marine heatwave. Journal of Experimental Biology, 227(11), jeb246812. 10.1242/jeb.246812

98. Sun, D., Yu, H., & Li, Q. (2022). Genome-Wide Differential DNA Methylomes Provide Insights into the Infertility of Triploid Oysters. Marine Biotechnology, 24(1), 18–31. 10.1007/s10126-021-10083-y

99. Suzuki, M. M., & Bird, A. (2008). DNA methylation landscapes: Provocative insights from epigenomics. Nature Reviews Genetics, 9(6), 465–476. 10.1038/nrg2341

100. Szklarczyk, D., Kirsch, R., Koutrouli, M., Nastou, K., Mehryary, F., Hachilif, R., Gable, A. L., Fang, T., Doncheva, N. T., Pyysalo, S., Bork, P., Jensen, L. J., & von Mering, C. (2023). The STRING database in 2023: Protein–protein association networks and functional enrichment analyses for any sequenced genome of interest. Nucleic Acids Research, 51(D1), D638–D646. 10.1093/nar/gkac1000

101. Thornhill, D. J., Lewis, A. M., Wham, D. C., & LaJeunesse, T. C. (2014). HOST-SPECIALIST LINEAGES DOMINATE THE ADAPTIVE RADIATION OF REEF CORAL ENDOSYMBIONTS: ADAPTIVE RADIATION OF SYMBIOTIC DINOFLAGELLATES. Evolution, 68(2), 352–367. 10.1111/evo.12270

102. Tomczyk, P. P., Kiedrzyński, M., Forma, E., Zielińska, K. M., & Kiedrzyńska, E. (2022). Changes in global DNA methylation under climatic stress in two related grasses suggest a possible role of epigenetics in the ecological success of polyploids. Scientific Reports, 12(1), 8322. 10.1038/s41598-022-12125-4

103. Torda, G., Donelson, J. M., Aranda, M., Barshis, D. J., Bay, L., Berumen, M. L., Bourne, D. G., Cantin, N., Foret, S., Matz, M., Miller, D. J., Moya, A., Putnam, H. M., Ravasi, T., Van Oppen, M. J. H., Thurber, R. V., Vidal-Dupiol, J., Voolstra, C. R., Watson, S.-A., … Munday, P. L. (2017). Rapid adaptive responses to climate change in corals. Nature Climate Change, 7(9), 627–636. 10.1038/nclimate3374

104. Trigg, S. A., Venkataraman, Y. R., Gavery, M. R., Roberts, S. B., Bhattacharya, D., Downey-Wall, A., Eirin-Lopez, J. M., Johnson, K. M., Lotterhos, K. E., Puritz, J. B., & Putnam, H. M. (2022). Invertebrate methylomes provide insight into mechanisms of environmental tolerance and reveal methodological biases. Molecular Ecology Resources, 22(4), 1247–1261. 10.1111/1755-0998.13542

105. Tweeten, K. A., & Morris, S. J. (2016). Flow cytometry analysis of DNA ploidy levels and protein profiles distinguish between populations of *Lumbriculus* (Annelida: Clitellata). Invertebrate Biology, 135(4), 385–399. 10.1111/ivb.12150

106. Van de Peer, Y., Mizrachi, E., & Marchal, K. (2017). The evolutionary significance of polyploidy. Nature Reviews Genetics, 18(7), 411–424. 10.1038/nrg.2017.26

107. Van der Auwera, G. A., & O’Connor, B. D. (2020). Genomics in the cloud: Using Docker, GATK, and WDL in Terra. O’Reilly Media.

108. Wadsworth, P., Wilson, A. E., & Walton, W. C. (2019). A meta-analysis of growth rate in diploid and triploid oysters. Aquaculture, 499, 9–16. 10.1016/j.aquaculture.2018.09.018

109. Wallace, D. C., & Fan, W. (2010). Energetics, epigenetics, mitochondrial genetics. Mitochondrion, 10(1), 12–31. 10.1016/j.mito.2009.09.006

110. Weiß, C. L., Pais, M., Cano, L. M., Kamoun, S., & Burbano, H. A. (2018). nQuire: A statistical framework for ploidy estimation using next generation sequencing. BMC Bioinformatics, 19(1), 122. 10.1186/s12859-018-2128-z

111. Weiss, M., Weigand, H., Weigand, A. M., & Leese, F. (2018). Genome-wide single- nucleotide polymorphism data reveal cryptic species within cryptic freshwater snail species—The case of the *Ancylus fluviatilis* species complex. Ecology and Evolution, 8(2), 1063–1072. 10.1002/ece3.3706

112. Wertheim, B., Beukeboom, L. W., & Van De Zande, L. (2013). Polyploidy in Animals: Effects of Gene Expression on Sex Determination, Evolution and Ecology. Cytogenetic and Genome Research, 140(2–4), 256–269. 10.1159/000351998

113. Wickham, H. (2016). Ggplot2. Springer Science+Business Media, LLC.

114. Xie, J., Sun, Y., Cao, Y., Han, L., Li, Y., Ding, B., Gao, C., Hao, P., Jin, X., Chang, Y., Song, J., Yin, D., & Ding, J. (2022). Transcriptomic and Metabolomic Analyses Provide Insights into the Growth and Development Advantages of Triploid *Apostichopus japonicus*. Marine Biotechnology, 24(1), 151–162. 10.1007/s10126-022-10093-4

115. Yeoh, S.-R., & Dai, C.-F. (2010). The production of sexual and asexual larvae within single broods of the scleractinian coral, *Pocillopora damicornis*. Marine Biology, 157(2), 351–359. 10.1007/s00227-009-1322-y

116. Yuan, J., Jiao, W., Liu, Y., Ye, W., Wang, X., Liu, B., Song, Q., & Chen, Z. J. (2020). Dynamic and reversible DNA methylation changes induced by genome separation and merger of polyploid wheat. BMC Biology, 18(1), 171. 10.1186/s12915-020-00909-x

117. Zhang, J., Liu, Y., Xia, E.-H., Yao, Q.-Y., Liu, X.-D., & Gao, L.-Z. (2015). Autotetraploid rice methylome analysis reveals methylation variation of transposable elements and their effects on gene expression. Proceedings of the National Academy of Sciences, 112(50). 10.1073/pnas.1515170112

118. Zhou, L., & Gui, J. (2017). Natural and artificial polyploids in aquaculture. Aquaculture and Fisheries, 2(3), 103–111. 10.1016/j.aaf.2017.04.003

119. Zhou, L., & Gui, J. (2023). Epigenetics in Hybridization and Polyploidization of Aquatic Animals. In F. Piferrer & H. Wang (Eds.), Epigenetics in Aquaculture (1st ed., pp. 287–299). Wiley. 10.1002/9781119821946.ch13

120. Zhou, W., Johnson, B. K., Morrison, J., Beddows, I., Eapen, J., Katsman, E., Semwal, A., Habib, W. A., Heo, L., Laird, P. W., Berman, B. P., Triche, T. J., & Shen, H. (2024). BISCUIT: An efficient, standards-compliant tool suite for simultaneous genetic and epigenetic inference in bulk and single-cell studies. Nucleic Acids Research, 52(6), e32. 10.1093/nar/gkae097

